# Integrated multi-omics reveals kidney metabolic remodeling following chronic exposure to real-world PM2.5 during aging

**DOI:** 10.64898/2026.12.08.772213

**Authors:** Peiqi Sun, Leticia U. C. de Castro, Alessia Romagnolo, Talita R. Sanches, Caroline F.H. Wikuats, Loes M. Butter, Nike Claessen, Mirela Aparecida Rodrigues Santinho, Iuri Jesus Oliveira, Hans J. Baelde, Bauke V. Schomakers, Frédéric M. Vaz, Joris J.T.H. Roelofs, Martin Strauch, Peter Boor, Paulo Hilario Nascimento Saldiva, Maria de F. Andrade, Jesper Kers, Sandrine Florquin, Lucia Andrade, Alessandra Tammaro

**Affiliations:** Department of Pathology, Amsterdam UMC Location University of Amsterdam, Amsterdam, The Netherlands; Amsterdam Cardiovascular Sciences, Diabetes and Metabolism, Amsterdam, The Netherlands; Laboratory of Basic Science in Renal Diseases (LIM-12), Division of Nephrology, School of Medicine, University of São Paulo, São Paulo, Brazil; Department of Pathology, Systems Pathology Research Group, Leiden University Medical Center, Leiden, The Netherlands; Institute of Astronomy, Geophysics and Atmospheric Sciences (IAG), University of São Paulo, São Paulo, Brazil; Institute of Physics, University of São Paulo, São Paulo, Brazil; Laboratory Genetic Metabolic Diseases, Amsterdam UMC Location University of Amsterdam, Amsterdam, The Netherlands; Core Facility Metabolomics, Amsterdam UMC location University of Amsterdam, Amsterdam, The Netherlands; Amsterdam Gastroenterology Endocrinology Metabolism, Inborn errors of metabolism, Amsterdam, The Netherlands; Amsterdam UMC location University of Amsterdam, Department of Laboratory Medicine, Laboratory Genetic Metabolic Diseases, Emma Children’s Hospital, Meibergdreef 9, Amsterdam, The Netherlands; Amsterdam Infection & Immunity, Amsterdam, The Netherlands; Institute of Pathology, RWTH University Hospital Aachen, Aachen, Germany; Laboratory of Environmental and Experimental Pathology (LIM-5), Department of Pathology, School of Medicine, University of São Paulo, São Paulo, Brazil; Department of Pathology, Erasmus Medical Center, Rotterdam, The Netherlands; Department of Internal Medicine, Nephrology division, Leiden University Medical Center, Leiden, The Netherlands

**Keywords:** Fine particulate matter (PM2.5), air pollution, exposome, kidney aging, multi-omics, pathomics, lipid metabolism, mitochondrial metabolism, peroxisomes

## Abstract

Long-term exposure to ambient fine particulate matter (PM2.5) is associated with declining kidney function, yet the pathological and molecular consequences of cumulative exposure during aging at tissue level remain poorly described. Here, male mice were exposed to real-world ambient PM2.5 or filtered air for 18 months, spanning early adulthood to old age, at a mean PM2.5 concentration of 13.9 µg/m³. Kidney functional assessment, electron microscopy, and AI-based quantitative histopathology (pathomics) were combined with integrated transcriptomic, lipidomic, and metabolomic profiling. Chronic PM2.5 exposure increased plasma creatinine levels and was associated with glomerular and tubular enlargement, without significant increases in proteinuria, urinary injury biomarkers, interstitial fibrosis, or macrophage infiltration. Integrated multi-omics analysis linked tubular enlargement to alterations in lipid metabolism and downregulation of translation-related programs. Molecular profiling revealed increased abundance of phosphatidylethanolamine and ether-linked phosphatidylethanolamine, alongside enrichment of PPARα-associated and peroxisomal lipid metabolic pathways. These alterations were accompanied by mitochondrial ultrastructural abnormalities, reduced abundance of respiratory chain complex I and II subunits, and changes in metabolic intermediates. Transcriptional changes further revealed detoxification and proteostasis-related stress responses in PM2.5-exposed kidney. Collectively, these findings identify coordinated metabolic remodeling and cellular stress responses as prominent features of the kidney response to cumulative PM2.5 exposure during aging, in the absence of overt inflammatory or fibrotic injury. The involvement of metabolic pathways implicated in kidney aging provides insights into how sustained environmental exposure may contribute to age-associated kidney vulnerability.

## 1 Introduction

Air pollution is a major component of the exposome and one of the leading environmental health risks worldwide (1–3). Among air pollutants, fine particulate matter with an aerodynamic diameter ≤2.5 μm (PM2.5) is of particular concern because of its ability to penetrate deep into the lungs and trigger systemic biological responses and organ damage (4–6). While the pulmonary and cardiovascular toxicity of PM2.5 has been extensively studied, growing evidence identifies the kidney as another vulnerable target organ (7–9).

Epidemiological studies have associated long-term PM2.5 exposure with declining kidney function, increased chronic kidney disease (CKD) incidence, and CKD-related mortality (10–15). Importantly, a large cohort study involving more than 2.4 million individuals demonstrated that the association between PM2.5 exposure and incident CKD was largely independent of diabetes, a major established risk factor for kidney disease (16). Globally, ambient PM2.5 exposure was estimated to contribute to approximately 211,000 CKD-related deaths in 2017 (13), with older individuals and those with pre-existing kidney disease being particularly vulnerable (14, 15). These findings raise concerns about the cumulative effects of PM2.5 exposure on kidney health during aging. Indeed, accelerated biological aging has been proposed as a potential mediator of the association between air pollution and CKD (17). Beyond systemic effects, evidence of direct kidney exposure is emerging. Ambient black carbon particles, a constituent of traffic-related particulate pollution, have been detected in human urine and kidney biopsy tissue, demonstrating that airborne particles can reach the kidney and may potentially exert local effects (18, 19).

The kidney may be particularly susceptible to circulating pollutants because of its high perfusion rate and central role in metabolic homeostasis and xenobiotic elimination. Within the kidney, the proximal tubule appears especially vulnerable. Recent studies have demonstrated that carbonaceous particles preferentially accumulate in the proximal tubular compartment in both mice and humans (19, 20). Consistent with these findings, we recently identified the accumulation of PM2.5-derived elements within proximal tubular lysosomes following chronic exposure to real-world ambient PM2.5 (9). Proximal tubular epithelial cells play a central role in xenobiotic uptake, metabolism, and excretion through specialized transporters and detoxification pathways, potentially facilitating intracellular accumulation of toxic compounds. Their high energy demands and reliance on mitochondrial fatty acid oxidation to sustain solute transport further render these cells particularly susceptible to disturbances in mitochondrial function and lipid metabolism(21, 22). Consistent with this vulnerability, experimental studies have shown that PM2.5 exposure can induce oxidative stress, mitochondrial dysfunction, inflammation, and tubular injury (23–25). In our previous work, we demonstrated that PM2.5 exposure exacerbates ischemia–reperfusion-induced kidney injury, promoting mitochondrial dysfunction, cellular senescence, and premature activation of aging-associated mechanisms in the kidney (23). More recently, we showed that six months of exposure to low concentrations of real-world ambient PM2.5 promotes maladaptive kidney repair following ischemic injury, accompanied by mitochondrial dysfunction, lysosomal stress, metabolic alterations and cellular senescence (9).

Despite these evidences, the long-term effects of exposure to real-world ambient PM2.5 on otherwise healthy kidneys remain poorly understood. Most experimental studies have focused on shorter exposure periods, higher particle concentrations, or the interaction of air pollution with pre-existing kidney injury (23–27). Whether cumulative exposure to environmentally relevant PM2.5 concentrations, from early adulthood into old can independently drive kidney dysfunction and structural and metabolic remodeling remains unknown. Addressing this gap may help elucidate the contribution of air pollution to age-related kidney function decline and identify the biological mechanisms underlying the observed epidemiological associations.

To address this question, we exposed mice to filtered air or real-world ambient PM2.5 for 18 months using a whole-body exposure chamber system, spanning adulthood to old age. We combined kidney functional assessment, AI-based quantitative histopathology (pathomics) with integrated transcriptomic, lipidomic, and metabolomic profiling to characterize kidney alterations and identify molecular pathways associated with long-term exposure.

## 2 Methods

### 2.1 Mice and whole-body exposure

Fifteen male, aged eight weeks (20–23 g) C57BL/6J mice were obtained from the animal facility at the School of Medicine, University of São Paulo (FMUSP), Brazil. Mice were randomly assigned to the filtered-air (FA; n = 7) or PM2.5 (n = 8) group. The sample size was determined based on previous studies using a similar experimental model (9, 23). All procedures involving animals followed the ARRIVE (Animal Research: Reporting of In Vivo Experiments) guidelines (28) and the National Institutes of Health Guide for the Care and Use of Laboratory Animals. Animals were maintained under standard housing conditions (regulated temperature, humidity, and a 12-hour light/dark cycle) with unrestricted access to food and water. During the 18-month exposure period, 2 mice in the filtered-air group died. Five and eight mice, respectively, survived to the study endpoint and were included in the final analyses.

Animals were maintained in whole-body inhalation chambers for PM2.5 or FA exposure over an 18-month period, from March 2022 through September 2023. The chambers were situated close to FMUSP, in the downtown area of São Paulo, a region heavily affected by traffic-related emissions from both light-duty and heavy-duty vehicles. Ambient air was drawn through a single inlet fitted with an impactor with a 2.5 µm aerodynamic cut-point to remove coarse particles, and was then split into two lines supplying the PM2.5 and filtered air (FA) chambers. Air entering the FA chamber was additionally passed through a high-efficiency particulate air (HEPA) filter. Particle concentrations in the PM2.5 chamber were not artificially enriched and thus reflected ambient levels.

### 2.2 Euthanasia and tissue collection

At the experimental endpoint, mice were anesthetized with ketamine (90 mg/kg) and xylazine (10 mg/kg, i.p.) and euthanized by exsanguination via cardiac puncture. Kidneys were then excised and the capsule was removed.

For histological analysis, tissue samples were fixed in 4% formalin for 24hours. Samples designated for ultrastructural analysis were fixed in EM-grade fixative (0.1 M phosphate buffer containing 3% PFA and 3% GA) following standard EM protocols. Tissue intended for cryosectioning was embedded in optimal cutting temperature (OCT) compound and stored at −80°C until sectioning. All remaining samples were stored under appropriate conditions until further processing.

All samples were assigned coded identifiers, and investigators performing the subsequent experimental measurements and data analyses remained blinded to the experimental group assignments until completion of the analyses.

### 2.3 Kidney Function

After blood and urine collection, the samples were centrifuged at 4,000 rpm for 10 min to separate blood components and remove possible debris from the urine. Serum creatinine was measured using a commercial kit (Labtest Diagnóstica S/A, Ref. 35, Lagoa Santa, MG, Brazil). Urinary kidney injury molecule-1 (KIM-1) levels were measured using the Mouse TIM-1/KIM-1/HAVCR DuoSet ELISA kit (DY1817, R&D Systems). Proteinuria was measured using a commercial kit Sensiprot (Labtest Diagnóstica S/A, Ref. 36, Lagoa Santa, MG, Brazil). Urinary sodium and potassium concentrations were measured using an EC 90 electrolyte analyzer (Erba Diagnostics, India), based on direct ion-selective electrode (ISE) technology. Plasma cystatin C levels were measured using the Mouse Cystatin C DuoSet ELISA kit (DY1238, R&D Systems). All ELISAs were performed according to the manufacturer’s instructions.

### 2.4 Ambient PM2.5 monitoring

PM2.5 concentrations were closely monitored throughout the exposure period. The monitoring system was placed approximately five meters from the exposure chambers. PM2.5 samples were collected daily (24-hour periods) on exposure days using two Partisol 2025i Sequential Air Samplers (Thermo Fisher Scientific, USA), each equipped with a 47 mm Teflon filter (2 μm pore size; Pall Corporation, USA) and a 47 mm quartz filter (QM-A; Whatman, UK).

Teflon filters were conditioned for 48 hours before weighing on a microbalance, reweighed after sampling, and analyzed for trace elements (Na, Mg, Al, Si, P, S, Cl, K, Ca, V, Cr, Mn, Fe, Ni, Cu, Zn, As, Se, Br, Rb, Sb, Pb) by ED-XRF spectrometry (Epsilon 5, Malvern Panalytical, UK/The Netherlands).

Quartz filters were pre-baked at 600°C for 6 hours to remove organic contaminants, weighed before and after sampling, and stored at −20°C until analysis. Organic carbon (OC) and elemental carbon (EC) were measured using a Lab OC-EC Aerosol Analyzer (Sunset Laboratory, USA) via the thermal-optical transmittance (TOT) method.

### 2.5 Pathomics analysis

Pathomics analysis was performed as previously described (9). Briefly, whole-slide images of 4-µm PASD-stained kidney sections from FA (n = 5) and PM2.5 (n = 8) mice were digitized using a Philips IntelliSite Pathology Solution UltraFast Scanner (0.25 µm/pixel, 40× equivalent magnification) and analyzed with FLASH, a deep learning–based histomorphometry platform (29). Glomeruli, tubules, and arteries were automatically segmented, and quantitative morphometric features were extracted at the individual object level.

Morphometric differences between PM2.5-exposed and FA mice were assessed using linear mixed-effects models (nlme package in R), with exposure group as the fixed effect and animal ID as a random intercept to account for the nested structure of object-level measurements (i.e., multiple glomeruli or tubules per mouse). Each feature was z-scored across all objects from both groups prior to model fitting, so that the resulting β coefficients represented the PM2.5–FA difference in standard deviation units and could be compared across features measured in different units. *P* values were adjusted for multiple testing within each anatomical compartment using the Benjamini–Hochberg method. Given the exploratory nature of the pathomics screening and the modest sample size, adjusted *P* < 0.25 was used to flag candidate associations for further investigation, consistent with common practice in exploratory multi-omics screens (30, 31). For selected morphometric features, the median value of all measured objects was calculated for each mouse. These animal-level median values were then used to compare the FA and PM2.5 groups.

### 2.6 Histology and Immunohistochemistry (IHC)

Kidney tissues were fixed in 4% formalin at 4 °C for 24 h, dehydrated through a graded ethanol series, cleared in xylene, and embedded in paraffin. Sections (4 µm thick) were cut and deparaffinized before histological staining or immunohistochemistry (IHC).

Sirius Red staining for collagen was performed as previously described (32). Briefly, deparaffinized kidney sections (4 μm) were rehydrated, pretreated with 0.2% phosphomolybdic acid for 5 min, stained with 0.1% Picrosirius Red (Direct Red 80, Sigma-Aldrich) in picric acid for 90 min, and differentiated with saturated picric acid. For periodic acid–Schiff with diastase (PAS-D) staining, sections were incubated with 0.25% diastase (α-amylase; Sigma-Aldrich, A3176-1MU) for 30 min at room temperature, oxidized with 1% periodic acid for 10 min, and stained with Schiff reagent (Merck, 109033) for 15 min. Sirius Red-stained slides were digitized using a Pannoramic MIDI digital slide scanner in fluorescence mode with a Texas Red (TxRed) fluorophore filter.

For IHC, deparaffinized sections were rehydrated and treated with 0.3% hydrogen peroxide to block endogenous peroxidase activity. Antigen retrieval was performed in citrate buffer (pH 6.0) at 95 °C for 10 min. Sections were incubated overnight at 4 °C with an anti-F4/80 primary antibody (Serotec, MAC497 ga; 1:200), followed by rabbit anti-rat IgG secondary antibody (Abcam, ab102248) for 15min and goat anti-Rabbit/polyHRP secondary antibody (DPVR110HRP) for 30min. Immunoreactivity was visualized with 3,3′-diaminobenzidine (DAB), followed by hematoxylin counterstaining.

For quantification of Sirius Red and F4/80 immunostaining, 5–8 randomly selected regions of interest (ROIs) were annotated per mouse using QuPath software (version 0.6.0). The positively stained area was expressed as a percentage of the total ROI area excluding large blood vessels, and the mean percentage was calculated for each mouse for subsequent statistical analysis.

### 2.7 Western blot

Approximately ten 4-µm-thick frozen kidney tissue sections obtained from snap-frozen samples per sample were lysed in RIPA buffer containing 50 mM Tris-HCl pH 7.5, 150 mM NaCl, 2 mM EDTA, 1% sodium deoxycholate, 1% NP-40, freshly supplemented with PhosSTOP phosphatase inhibitor cocktail (Roche, catalog no. 04906837001) and protease inhibitor cocktail (Sigma, P8340). Proteins were denatured under reducing conditions, separated on Bolt™ Bis-Tris Plus Mini Protein Gels (4–12%, 1.0 mm, WedgeWell™ format; Invitrogen, Cat. No. NW04127BOX), and transferred onto PVDF membranes (Thermo Scientific™, Cat. No. 88518). Membranes were probed with an anti-OXPHOS antibody cocktail (Abcam, STN-19467; 1:250), with tubulin (Sigma-Aldrich, T0198; 1:20,000) as a loading control. Protein bands were visualized using an enhanced chemiluminescence (ECL) detection system (Thermo Scientific™ Pierce™ ECL Western Blotting Substrate, Cat. No. 32106), imaged on an Amersham ImageQuant 800, and quantified using ImageJ software (v1.54g, National Institutes of Health, USA). For quantification, protein levels normalized to tubulin within each blot, pooled across independent experiments.

### 2.8 Electron microscopy

Kidney tissue was fixed in EM-grade fixative at room temperature and stored at 4 °C until processing. Following a wash in distilled water, tissue was post-fixed in 1% osmium tetroxide (in ddH_2_O) for 1 h, then dehydrated through a graded ethanol series (70%, 70%, 80%, 96%, 100%, 100%; 15 min per step). Samples were infiltrated overnight in a 1:1 mixture of Epon resin (Electron Microscopy Sciences) and propylene oxide, transferred to 100% Epon the next day, incubated for 3 h at 37 °C, and polymerized at 65 °C for 2 days. Ultrathin sections were cut with a diamond knife (Diatome) on a Leica Ultracut UC7 ultramicrotome and contrasted with uranyl acetate (UA Zero; Agar Scientific) and lead citrate (Electron Microscopy Sciences, cat. #22410). Imaging was performed on a JEOL JEM-1400 transmission electron microscope (80 kV) equipped with an Emsis Xarosa camera.

### 2.9 RNA-seq library preparation and sequencing

Total RNA was extracted from fresh-frozen mouse kidney tissue using TRIzol Reagent (Invitrogen) and purified with the RNeasy mini kit (Qiagen #74104). RNA integrity was assessed using an Agilent 2100 Bioanalyzer, and samples with RIN > 7 were used for library preparation. RNA-seq was performed using kidney samples from FA (n = 5) and PM2.5 (n = 8) mice. Stranded mRNA libraries in one batch were generated using the TruSeq Stranded mRNA LT Sample Prep Kit (Illumina) according to the manufacturer’s instructions. Libraries were sequenced on an Illumina NovaSeq X Plus platform to generate paired-end 151-bp reads. The average sequencing yield was approximately 3.42 Gbp per kidney sample, ranging from 2.7 to 4.4 Gbp.

Raw reads were quality-checked using FastQC (v0.12.1), trimmed with Trimmomatic (v0.39), and reads shorter than 75 bp after trimming were discarded. Clean reads were aligned to the mouse reference genome GRCm39 with GENCODE M30 annotation using STAR (v2.6.1d) in two-pass mode. Gene-level counts were generated using featureCounts from the Subread package (v2.0.8). Lowly expressed genes were filtered out by retaining genes with raw counts ≥15 in at least 50% of samples across all groups.

Regularized log (rlog)-transformed expression values were used for principal component analysis (PCA) (33). Differential gene expression analysis was performed using DESeq2 (v1.46.0) in R (v4.4.2), with exposure group as the sole variable in the statistical design (∼ Group). Differentially expressed genes (DEGs) were defined as genes with a Benjamini–Hochberg (BH) - adjusted *P* value < 0.05, followed by an absolute log_2_ fold-change threshold of 0.5. To capture complementary biological information at different levels of resolution, distinct gene set collections were used for Gene set variation analysis (GSVA), Over-representation analysis (ORA), and gene set enrichment analysis (GSEA). To generate pathway-level transcriptomic features for subsequent multi-omics integration using mixOmics, GSVA was performed on log-transformed expression data using mouse Hallmark gene sets with a Gaussian kernel to generate pathway-level scores for individual samples. Leave-one-out sensitivity analysis was performed by sequentially excluding each animal and recalculating GSVA scores for the remaining samples using the same parameters to assess the stability of sample-level pathway scores.

ORA of Gene Ontology (GO) terms and Kyoto Encyclopedia of Genes and Genomes (KEGG) pathways was performed separately for upregulated and downregulated DEGs using clusterProfiler (v4.14.6) (34), based on hypergeometric testing. Gene expression changes within selected KEGG pathways were visualized using the Pathview R package by mapping gene-level log_2_ fold changes onto KEGG pathway diagrams (35). To complement DEG-based enrichment analysis, GSEA was performed using Reactome gene sets from the Molecular Signatures Database (MSigDB, mouse collection, v2024.1), using a pre-ranked list of all retained expressed genes ordered by log_2_ fold change. For both analyses, BH-adjusted *P* < 0.05 was considered significant. Transcription factor (TF) activities were inferred using decoupleR with the mouse CollecTRI regulatory network containing known TF–target gene interactions and the univariate linear model (ULM) method, based on DESeq2 Wald statistics from all retained genes (36, 37). The top 10 positively and negatively scored TFs were selected for visualization. Data visualization was performed using ggplot2 (v4.0.3) (38).

### 2.10 LC-MS based lipidomics and metabolomics

Approximately 20 mg of frozen kidney tissue from FA (n = 5) and PM2.5 (n = 8) mice, the same animals used for pathomics and RNA-seq analysis, was collected on dry ice and stored at −80 °C until extraction. Lipidomics was performed as previously described (39, 40), using an Ultimate 3000 binary HPLC system coupled to a Q Exactive Plus Orbitrap mass spectrometer operated in positive and negative electrospray ionization modes, at the Metabolomics Facility of Amsterdam UMC. Data were processed using a modified XCMS-based R pipeline and normalized to internal standards and tissue mass. Lipidomic profiling identified a total of 2,273 lipid species across 63 lipid classes using both normal-phase (NP) and reversed-phase (RP) chromatography. Statistical differences were assessed on log_2_-transformed normalized lipid abundances using Welch’s unpaired t-tests. *P* values were adjusted for multiple testing using the Benjamini–Hochberg (BH) procedure across all testable lipid species before NP/RP redundancy filtering. Although no lipid remained statistically significant after FDR correction (FDR < 0.05), nominal *P* < 0.05 and absolute log_2_ fold change > 0.5 were used as exploratory thresholds for identifying candidate lipid species. For each lipid class, class-level abundances were calculated as the summed abundance of all detected lipid species assigned to that class.

To minimize redundancy between NP and RP measurements, NP-derived PE(O+P), PC(O+P), LPC(O+P), LPE(O+P), LPC, and LPE species were prioritized over their RP-derived counterparts (O/P ether species or 1-/2-acyl isomers), resulting in the exclusion of 411 RP entries. Of the remaining 1,862 lipid species, 25 containing missing values were excluded, leaving 1,837 species for PCA, partial least squares discriminant analysis (PLS-DA), and DIABLO multi-omics integration. Following log_2_ transformation and autoscaling, unsupervised PCA was first performed to visualize overall data structure, followed by supervised PLS-DA to evaluate group separation. Variable Importance in Projection (VIP) scores from the PLS-DA model estimated each lipid species’ contribution to class separation; the model was constructed using two latent variables, and its classification performance was evaluated using leave-one-out cross-validation (LOOCV).

Metabolomics was performed as previously described (40, 41). Metabolites were separated by HPLC and analyzed by high-resolution mass spectrometry in both positive and negative electrospray ionization modes. Identification was based on exact mass and retention time, and abundances were normalized to internal standards (one per major metabolite class). This approach is semi-quantitative, and changes were interpreted in the context of consistent trends within metabolite classes. Annotated metabolites follow the Human Metabolome Database (HMDB; www.hmdb.ca). Statistical differences were assessed on normalized data using unpaired t-tests. Metabolite-level *P* values were separately adjusted using the BH procedure.

### 2.11 MixOmics

Multi-omics integration was performed using the DIABLO framework implemented in the R package mixOmics (42). Transcriptomic, lipidomic, and metabolomic data were obtained from bulk kidney tissue, while pathomics features were derived from histological images. The integration included 13 mice (FA, n = 5; PM2.5, n = 8), with matched data across all four blocks.

For the individual feature-level DIABLO analysis, all QC-filtered genes (n = 15,291, rlog-transformed), lipid species (n = 1,837, after removing 411 RP-derived entries and 25 species with missing values), metabolites (n = 113), and pathomics features (n = 33, after removing zero-variance features) were included. For object-level pathomics measurements, the median value per animal was used as the sample-level input. Lipidomic and metabolomic abundances were log_2_-transformed before integration. The DIABLO design matrix was specified with an off-diagonal value of 0.1 to prioritize discrimination between experimental groups while assigning a low weight to correlations between data blocks. Data blocks were centered and scaled during integration. Feature selection was set to retain approximately 10% of the features from each block, resulting in 1,529 genes, 184 lipid species, 11 metabolites, and 3 pathomics features. Subsequent analyses focused on component 1 to characterize the integrated multi-omics patterns associated with PM2.5 exposure.

For the Hallmark pathway-level DIABLO analysis, transcriptomic data were summarized into 50 pathway-level GSVA scores using mouse Hallmark gene sets, covering 3560 unique genes (23.28% of the 15291 expressed genes). Pairwise overlap among Hallmark gene sets was assessed using the Jaccard similarity coefficient. The lipidomic, metabolomic, and pathomics blocks remained the same as those used in the individual feature-level DIABLO analysis. The same DIABLO design matrix (off-diagonal value = 0.1) and 10% feature selection criterion were applied, resulting in 5 Hallmark pathways, 184 lipid species, 11 metabolites, and 3 pathomics features. Analyses focused on component 1 to assess the consistency of integrated multi-omics patterns across different transcriptomic feature representations.

Weighted-average variate score plots were generated to visualize sample distributions, while variable loading plots and Circos plots were used to visualize selected features and cross-block associations.

### 2.12 Statistical analysis

All statistical analyses were performed using GraphPad Prism 10 (GraphPad Software, San Diego, CA) and R (v4.4.2) software (R Foundation for Statistical Computing, Vienna, Austria). Data distribution was assessed using the Shapiro–Wilk test. For consistency across figures, data are presented as mean ± SEM, with individual data points representing individual animals. Unless otherwise specified in the figure legends, statistical comparisons were performed using unpaired t-tests or Mann–Whitney tests, depending on data distribution. A *P* value < 0.05 was considered statistically significant.

## 3 Results

### 3.1 Chronic real-world PM2.5 exposure alters kidney function and morphology

To investigate the kidney effects of cumulative exposure to real-world PM2.5 during aging, mice were exposed to ambient PM2.5 or filtered air (FA) for 18 months using an established whole-body exposure chamber located near a high-traffic area in São Paulo, Brazil (9) (**Figure 1A**). Throughout the monitoring period, the mean PM2.5 concentration on exposure days was 13.9 µg/m³. In total, 37.7% of exposure days exceeded the WHO 24-h guideline value of 15 µg/m³ (**Figure 1B**). Particle composition analysis revealed that PM2.5 consisted of black carbon (11.10%), inorganic elements (18.41%), and other components, including organic carbon (70.49%) (**Figure 1C**). Sodium (Na), magnesium (Mg), aluminum (Al), silicon (Si), sulfur (S), calcium (Ca), and iron (Fe) were the most abundant inorganic constituents. To assess the effects of chronic PM2.5 exposure on kidney function, we measured plasma and urinary markers of kidney function and injury. After 18 months of exposure, plasma creatinine levels were significantly elevated in PM2.5-exposed mice compared with filtered-air (FA) controls, whereas plasma cystatin C levels show an increased trend but did not reach statistical significance (**Figure 1D**). Urinary osmolality and sodium and potassium excretion, assessed after 9 and 18 months, showed no significant differences between groups at the 18-month endpoint (**Supplementary Table S1**). Similarly, proteinuria, a marker of glomerular filtration, and urinary KIM-1, a marker of tubular damage, did not differ significantly between groups (**Supplementary Figure S1A**).

**Figure 1.**
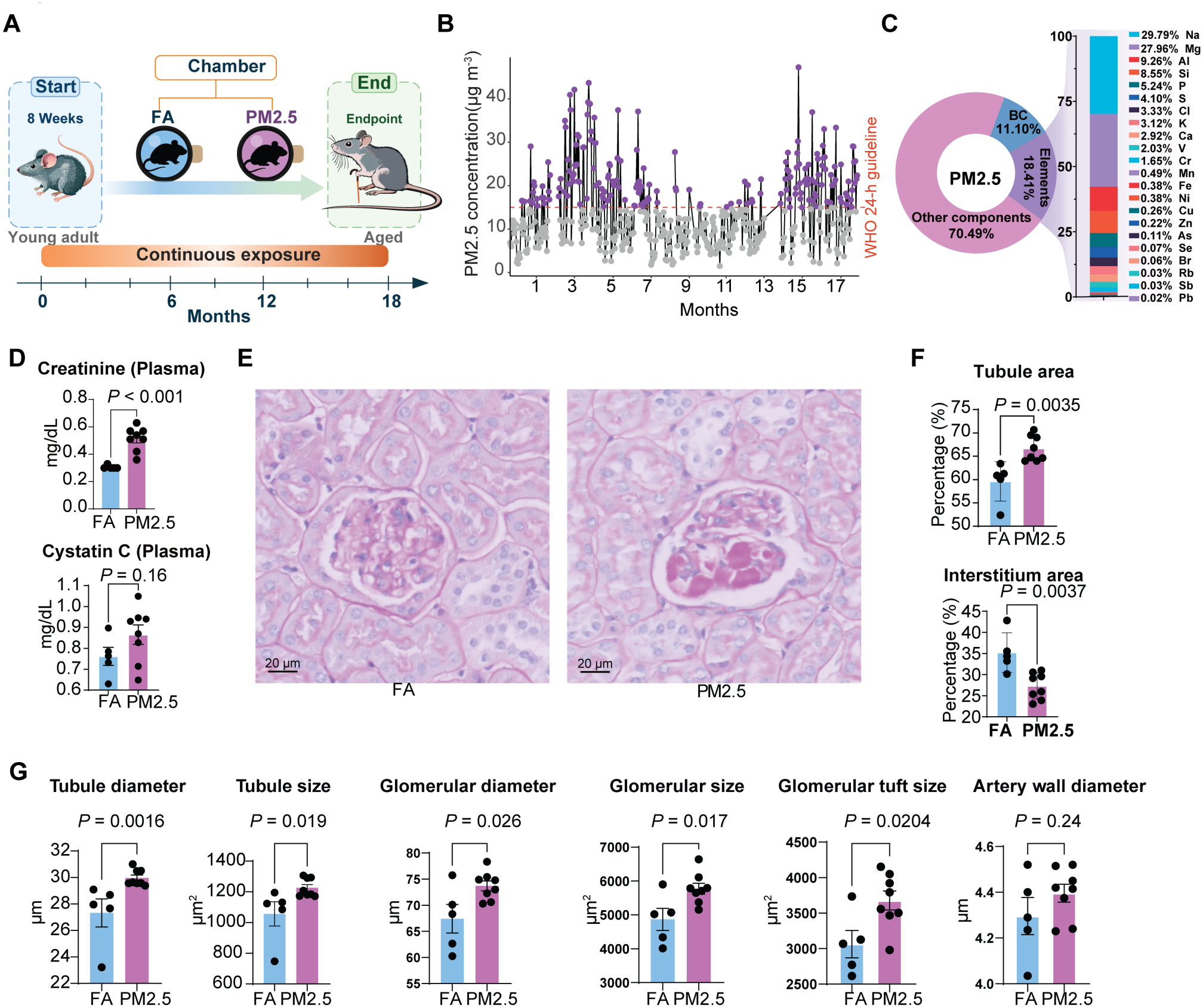
Chronic real-world PM2.5 exposure impairs renal function and reveals exploratory renal structural remodeling. **(A)** Schematic of the experimental design (FA: filtered air). **(B)** Daily PM2.5 concentrations (*µ*g/m^3^) during the exposure period. The dashed red line indicated the WHO 24-h PM2.5 guideline value of 15 *µ*g/m^3^. Purple dots indicated days above the guideline, and gray dots indicated days below the guideline. **(C)** Chemical composition of collected PM2.5. The left pie chart showed the major mass components, and the right stacked bar showed the detailed elemental composition. **(D)** Plasma creatinine and cystatin C levels at the 18-month endpoint. Data were analyzed using unpaired t-test. **(E)** Representative PAS-D-stained kidney sections showing glomerular morphology in FA and PM2.5-exposed mice, including a glomerulus with hyaline thrombi in the PM2.5-exposed group. **(F)** Quantification of tubule area and interstitium area percentage from pathomics analysis in FA and PM2.5-exposed kidneys. Data were analyzed by unpaired t-test. **(G)** Animal-level analysis of renal morphometric features, including tubule diameter, tubule size, glomerular size, glomerular diameter, glomerular tuft size, and arterial wall diameter. Each dot represents the median value of the corresponding morphometric feature from an individual mouse. Tubule diameter and tubule size were analyzed using the Mann–Whitney test, whereas others were analyzed using an unpaired t-test

Histological analysis revealed that 50% of kidney samples from PM2.5-exposed mice exhibited glomerular hyaline pseudo-thrombi, a feature associated with kidney aging (43) (**Figure 1E**). Ultrastructural analysis by electron microscopy further showed reduced glomerular endothelial fenestrations in PM2.5-exposed kidneys (**Supplementary Figure S1B**), suggestive of early changes in the glomerular filtration barrier.

To quantitatively assess kidney morphological alterations beyond conventional histopathology, we next applied AI-based quantitative histopathology (Pathomics) (29). This approach provided quantitative morphometric features at both the whole-section and the individual-structure level. At the whole-section level, PM2.5-exposed kidneys displayed a significantly increased tubular area (*P* = 0.0035), accompanied by a reduced interstitial area (*P* = 0.0037) (**Figure 1F**). In contrast, glomerular and arterial area fractions did not differ significantly between groups (*P* = 0.07 and *P* = 0.68, respectively; **Supplementary Figure S1C**).

To further characterize PM2.5-associated morphological alterations while accounting for the clustering of individual structures within animals, we performed linear mixed-effects analyses of glomerular, tubular, and arterial morphometric features (**Supplementary Figure S1D**). Given the exploratory nature of this analysis and the number of features tested, an adjusted *P* value < 0.25 was used to identify potential differences. The largest positive associations were observed for glomerular size (standardized coefficient = 0.38, adjusted *P* = 0.199), glomerular diameter (0.34, adjusted *P* = 0.199), glomerular tuft size (0.30, adjusted *P* = 0.199), tubule diameter (0.22, adjusted *P* = 0.145) and tubule size (0.15, adjusted *P* = 0.165). Arterial wall diameter showed a smaller positive association (0.10, adjusted *P* = 0.229). Full results are provided in **Supplementary Table S2**. These findings indicate a consistent direction of morphological changes, with larger glomerular and tubular sizes observed following chronic PM2.5 exposure. To further substantiate these morphological findings at the individual-animal level, we performed animal-level analyses using median values for each mouse, revealing significant increases in glomerular size, glomerular diameter, glomerular tuft size, tubule diameter, and tubule size in PM2.5-exposed kidneys (*P* < 0.05 for all comparisons; **Figure 1G**). The observed tubular enlargement may reflect tubular hypertrophy, although this interpretation warrants further investigation. Notably, no significant increases in interstitial fibrosis or macrophage infiltration were detected (**Supplementary Figure S1E,F**). Collectively, these findings suggest that prolonged exposure to real-world PM2.5 during aging is associated with alterations in kidney function and subtle glomerular and tubular morphological changes, in the absence of overt fibrotic or inflammatory responses.

### 3.2 Integrated multi-omics identifies a lipid metabolic signature discriminating PM2.5-exposed kidneys

To investigate the molecular changes associated with chronic PM2.5 exposure and their relationship with kidney morphology, we integrated bulk transcriptomic (RNA-seq), lipidomic, metabolomic and pathomics data using DIABLO framework implemented in mixOmics (44). Following quality control and data preprocessing, the resulting datasets included 15,291 genes, 1,837 lipid species after removal of potential overlapping measurements, and 113 metabolites. The complete multiomics datasets are provided in **Supplementary Table S3**. We subsequently integrated these molecular datasets with 33 pathomics features derived from the same kidney samples. To explore the multi-omics patterns while maintaining model sparsity and biological interpretability, we applied a 10% feature selection threshold to each data block for both components. For component 1, this resulted in the selection of 1,529 genes, 184 lipid species, 11 metabolites, and 3 pathomics features, comprising 1,727 features in total (**Supplementary Table S4**). Correlations between the molecular data blocks ranged from 0.91 to 0.94, while correlations between the pathomics and molecular data blocks ranged from 0.75 to 0.82 (**Figure 2A**). The loading plots further highlighted the contributions of individual features to the integrated multi-omics signature, including top 30 genes and lipid species, together with selected metabolites and pathomics (**Figure 2B**). Among the molecular features, genes such as *Uqcrc2, Immt, and Prnp, Aco2,* together with multiple phosphatidylethanolamine (PE) and ether-linked phosphatidylethanolamine [PE(O+P)] species, selected dihexosylceramide (Hex2Cer) species, carnosine, and S-adenosylhomocysteine (SAH), were positively associated with the PM2.5 exposure. At the pathomics level, tubular area and tubular diameter exhibited positive loadings, whereas interstitial area showed a negative loading in relation to PM2.5 exposure. To further characterize the biological processes represented by the DIABLO-selected genes, we calculated log_2_ fold changes (log_2_FC) between the PM2.5 and FA groups using DEseq2. Based on the sign of log_2_FC, the selected genes were divided into two groups: 940 genes with higher expression (positive log_2_FC) and 589 genes with lower expression (negative log_2_FC) in the PM2.5 group. GO Biological Process (GO BP) enrichment analysis was then performed separately for these two gene sets. Genes with higher expression in the PM2.5 group were predominantly enriched in fatty acid metabolism-related processes, including fatty acid metabolic processes, fatty acid oxidation, lipid catabolism (**Figure 2C**), consistent with the lipid metabolic remodeling observed in the lipidomics block. In contrast, genes with lower expression in the PM2.5 group were primarily enriched in translation-related processes, including cytoplasmic translation, ribosome biogenesis, and ribosomal small subunit assembly (**Figure 2D**).

**Figure 2.**
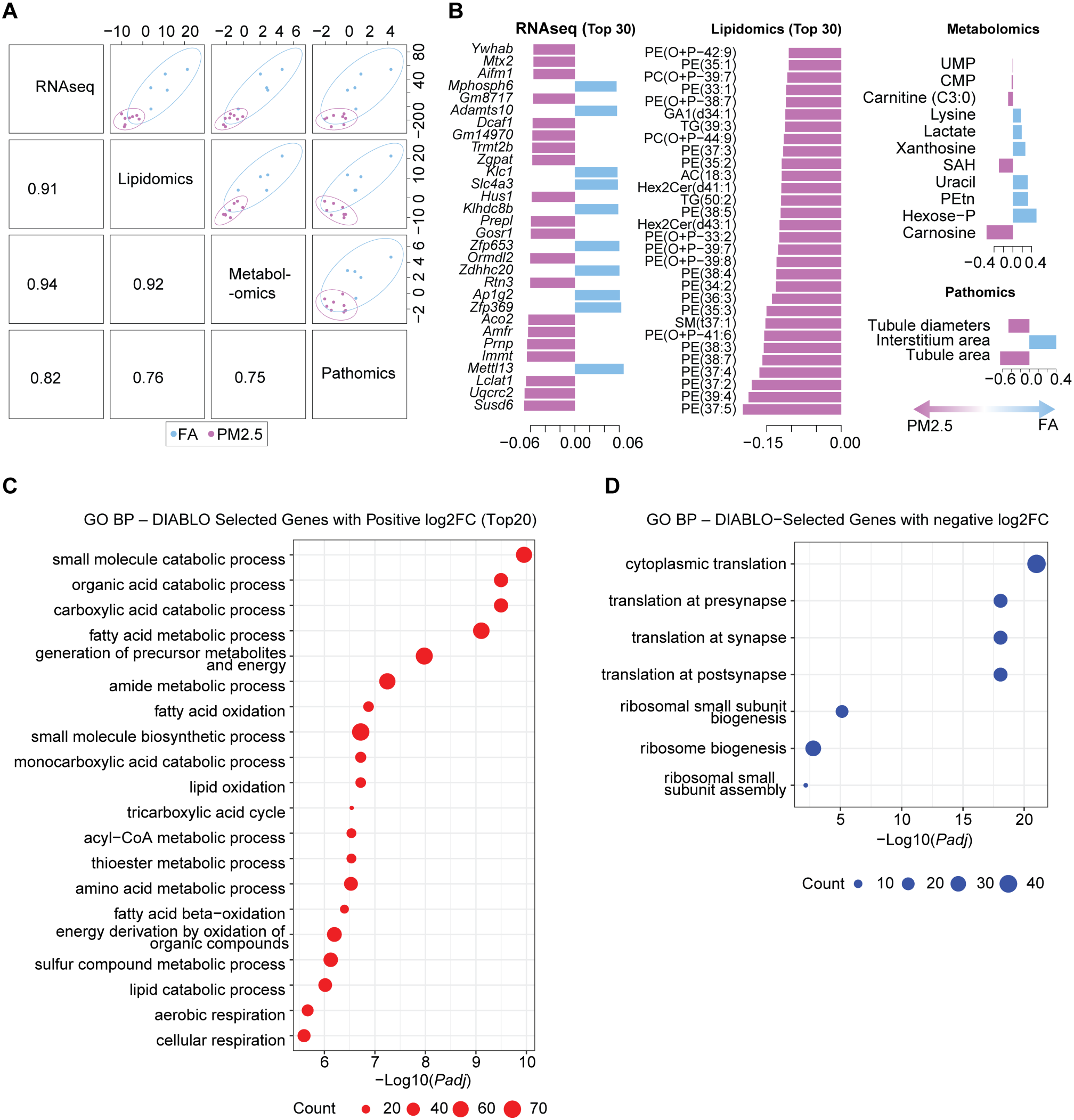
Integrative sparse partial least-squares discriminant analysis using mixOmics revealed multi-omics signatures associated with tubular enlargement. **(A)** Pairwise scatter plots and Pearson correlation coefficients between first-component scores from each dataset (RNA-seq, lipidomics, metabolomics, and pathomics) in the DIABLO integration analysis. Blue and pink ellipses represent 95% confidence regions for the FA and PM2.5 groups, respectively. **(B)** Loading plots showing the RNA-seq Hallmark gene sets, lipid classes, metabolites, and pathomics features selected by DIABLO on component 1 and their contributions to group separation. Bars pointing left (negative loading) indicate features contributing to the PM2.5 group, and bars pointing right (positive loading) indicate features contributing to the FA group. **(C)** Top 20 enriched Gene Ontology–Biological Process (GO-BP) terms among DIABLO-selected genes with higher expression (positive log_2_FC) in the PM2.5 group. Terms were ranked by adjusted *P* value (*P*_adj_ < 0.05). Dot size represents the number of genes associated with each term. **(D)** Gene Ontology–Biological Process (GO-BP) enrichment analysis of DIABLO-selected genes with lower expression (negative log_2_FC) in the PM2.5 group. Significantly enriched terms (*P*_adj_ < 0.05) are shown, ranked by *P*_adj_. Dot size represents the number of genes associated with each term.

To further explore the multi-omics patterns at the pathway level, we performed an additional DIABLO analysis using Hallmark gene set variation analysis (GSVA) scores instead of individual gene expression profiles, while retaining the lipidomic, metabolomic, and pathomics data blocks. This analysis allowed us to assess whether the major multi-omics patterns observed in the gene-level model were preserved when transcriptomic data were represented at the pathway level. Briefly, the transcriptomic block comprised GSVA scores for 50 mouse Hallmark gene sets, covering 3,560 unique genes (23.28% of the 15,291 expressed genes). Leave-one-out analysis demonstrated high stability of GSVA scores, with a median Spearman correlation of 0.993 and a minimum observed correlation of 0.895 (**Supplementary Table S5, Sheet 1**). The Hallmark gene sets showed a median gene coverage of 88.48% and generally low pairwise gene overlap (median Jaccard similarity = 0.008) (**Supplementary Table S5, Sheets 2 and 3**). Consistent with the gene-level DIABLO analysis, we applied the same 10% feature selection threshold to each data block, resulting in the selection of 5 Hallmark pathways, 184 lipid species, 11 metabolites, and 3 pathomics features. The pathway-level DIABLO analysis identified five Hallmark pathways: fatty acid metabolism, protein secretion, androgen response, bile acid metabolism, and xenobiotic metabolism. These pathways all showed positive associations with the PM2.5 group (**Supplementary Figure S2A**). Among these, fatty acid metabolism exhibited the strongest positive loading associated with PM2.5 exposure, further supporting the lipid metabolic remodeling identified in the gene-level DIABLO analysis. The circos plot further revealed positive correlations between fatty acid metabolism and tubular area and diameter (**Supplementary Figure S2B**). Furthermore, multiple PE and ether-PE species, carnosine, tubular area, and tubular diameter remained prominent contributors to the multi-omics signature, highlighting consistent metabolic and morphological changes across the two DIABLO analyses.

Collectively, these findings highlight lipid metabolic remodeling as a prominent feature of chronic PM2.5 exposure, characterized by alterations in fatty acid metabolism-related transcriptional programs and specific lipid classes ad species. The consistent multi-omics patterns observed across gene-level and pathway-level DIABLO analyses further suggest a close association between lipid metabolic remodeling and tubular morphological alterations in the kidney.

### 3.3 Chronic PM2.5 exposure is associated with extensive kidney lipid remodeling

The integrated multi-omics analysis highlighted alterations in fatty acid metabolism-related pathways and lipid species associated with tubular morphological features. Given the reliance of proximal tubular cells on fatty acid oxidation as a major energy source, we next examined proximal tubular cells using transmission electron microscopy (TEM) to investigate potential lipid accumulation and associated ultrastructural changes following chronic PM2.5 exposure. Qualitative examination revealed intracellular electron-lucent and electron-dense structures compatible with lipid accumulation in proximal tubular epithelial cells **(Figure 3A**). Although these observations provide ultrastructural context for the lipidomic findings, they do not establish differences in lipid abundance or composition between exposure groups.

**Figure 3.**
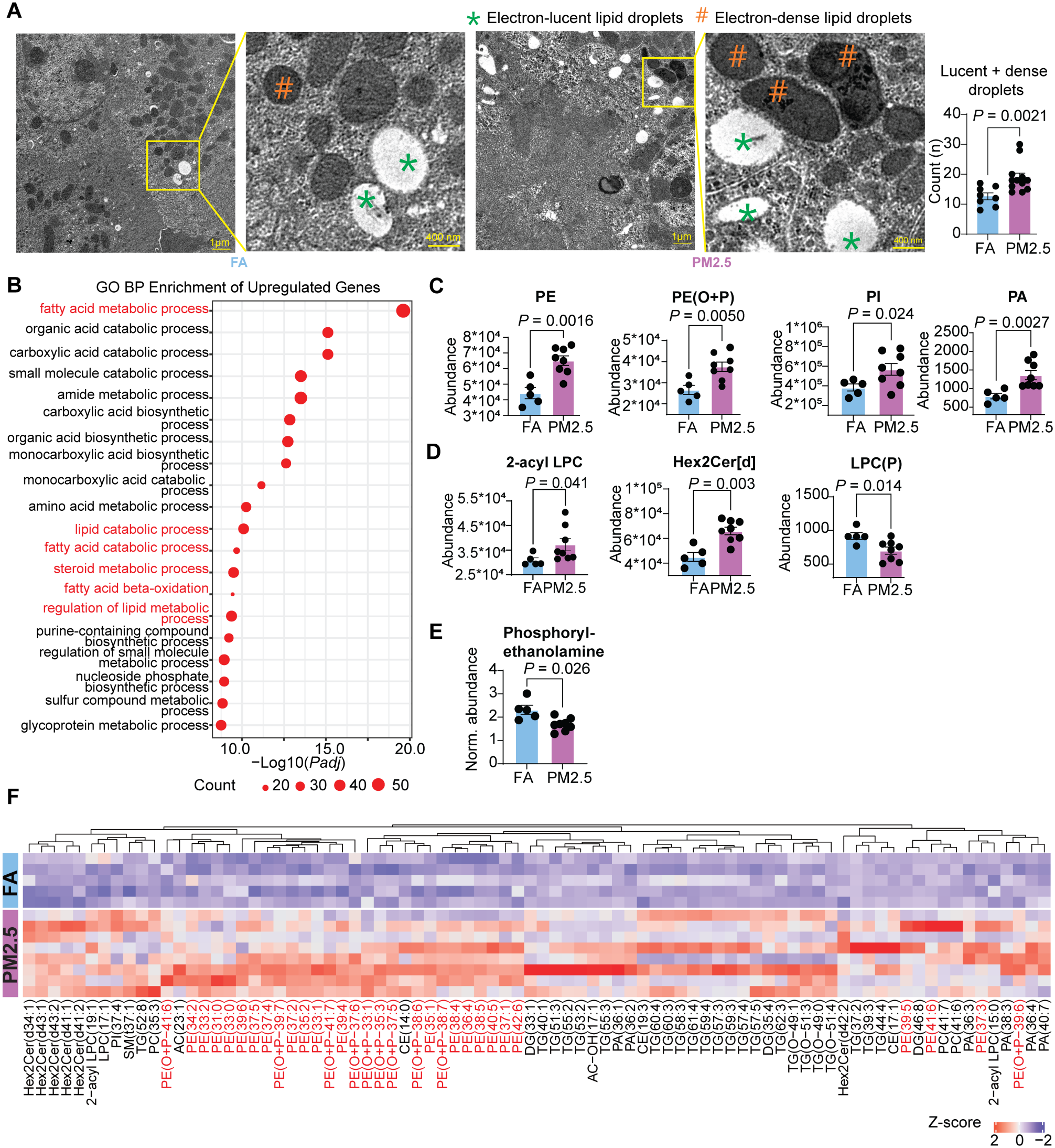
Chronic PM2.5 exposure is associated with extensive kidney lipid remodeling. **(A)** Representative transmission electron microscopy (TEM) images of proximal tubular epithelial cells from FA- and PM2.5-exposed kidneys. Green asterisks (*) indicate electron-lucent areas consistent with lipid droplets lost during sample processing, whereas orange hash symbols (#) indicate preserved electron-dense lipid droplets. **(B)** Gene Ontology–Biological Process (GO-BP) enrichment analysis of upregulated genes. Dot size represents gene count. Red labels indicated pathways related to lipid metabolism. **(C)** Normal-phase (NP) lipidomics class-level analysis in PM2.5-exposed kidneys compared with filtered-air (FA) controls, including phosphatidylethanolamine (PE), ether-linked phosphatidylethanolamine [PE(O+P)], phosphatidylinositol (PI), and phosphatidic acid (PA). PA was analyzed using the Mann–Whitney test, whereas the other lipid classes were analyzed using an unpaired t-test. **(D)** Reversed-phase (RP) lipidomics class-level analysis in PM2.5-exposed kidneys compared with FA controls, including 2-acyl lysophosphatidylcholine (2-acyl LPC), dihexosylceramide [Hex2Cer(d)], and plasmalogen lysophosphatidylcholine [LPC(P)]. All lipid classes were analyzed using an unpaired t-test. **(E)** Normalised abundance of phosphorylethanolamine in FA and PM2.5-exposed kidneys. Data were analysed by unpaired t-test. **(F)** Heatmap showing relative abundance (z-score) of differentially abundant lipid species in FA and PM2.5-exposed kidneys. Each column represented an individual sample, and each row represented a lipid species. Color scale indicated row-wise z-score, with red indicating higher and blue indicating lower relative abundance. PE and ether-linked PE species were highlighted in red in the column labels.

To further investigate the molecular basis of the lipid-related signature identified by DIABLO multi-omics integration, we next performed functional enrichment. Using thresholds of adjusted *P* < 0.05 and |log_2_ fold change| > 0.5, we identified 1,306 downregulated and 841 upregulated genes in PM2.5-exposed kidneys (**Supplementary Figure S3A**). Detailed results of GO, KEGG, and Reactome GSEA enrichment analyses are provided in **Supplementary Table S6**. GO enrichment analysis of upregulated genes revealed lipid-related processes, including fatty acid metabolism, lipid catabolism, fatty acid catabolism, and steroid metabolism (**Figure 3B**). Consistently, enrichment analysis from Reactome Pathway Database identified significant enrichment of the Metabolism of Lipids pathway (NES = 1.64, adjusted *P* < 0.0001; **Supplementary Figure S3B**), supporting broad transcriptional alterations in kidney lipid metabolism following prolonged PM2.5 exposure.

We next investigated whether these transcriptional alterations were accompanied by changes in kidney lipid composition. Lipidomic profiling identified 2,273 lipid species across 63 lipid classes using normal-phase (NP) and reversed-phase (RP) chromatography. At the lipid class level, NP lipidomics revealed significantly higher abundances of several glycerophospholipid classes in PM2.5-exposed kidneys, including phosphatidylethanolamine (PE), ether-linked phosphatidylethanolamine [PE(O+P)], phosphatidylinositol (PI), and phosphatidic acid (PA) (**Figure 3C**). In RP lipidomics, 2-acyl lysophosphatidylcholine (2-acyl LPC), dihexosylceramide (Hex2Cer) showed increased abundance, whereas plasmalogen lysophosphatidylcholine [LPC(P)] was decreased (**Figure 3D**). All of these are related to membrane lipid composition and metabolism. In addition, triacylglycerols (TG) from RP, a class of neutral storage lipids, and acylcarnitines (AC) from NP also showed increased abundance (**Supplementary Figure S3C**). Notably, increased PE and ether-linked PE abundance was accompanied by reduced phosphoethanolamine levels from metabolomics (**Figure 3E**), consistent with alterations in phosphatidylethanolamine metabolism. Using thresholds of *P* < 0.05 and |log_2_ fold change| > 0.5, we identified 269 altered lipid species, of which 265 showed increased and four decreased abundance in PM2.5-exposed kidneys (**Supplementary Figure S3D**). A heatmap of lipid species meeting *P* < 0.01 illustrated differences in lipid abundance patterns across glycerophospholipids, glycosphingolipids, sphingomyelins, acylcarnitines, and neutral lipids, including diacylglycerols, triacylglycerols, and cholesteryl esters, with particularly prominent increases in PE and ether-linked PE species in PM2.5-exposed kidneys (**Figure 3F**).

To further characterize these alterations at the individual lipid-species level, we performed unsupervised PCA and supervised PLS-DA. To minimize redundancy between normal-phase and reversed-phase measurements, 1,837 lipid features were retained for these multivariate analyses, as described in the Methods. PCA showed partially overlapping distributions between FA- and PM2.5-exposed kidneys, with PC1 explaining 24.58% of the total variance (**Supplementary Figure S3E**). PLS-DA was further used to explore lipidomic variation and identify the lipid species contributing most strongly to the model, with component 1 explaining 22.78% of the variance in the lipidomic dataset (**Supplementary Figure S3F**).

Variable importance in projection (VIP) analysis identified Hex2Cer and PE species among the highest-ranking contributors to the PLS-DA model (**Supplementary Figure S3G**), further drawing attention to these lipid species within the PM2.5-associated lipidomic profile.

Together, these findings indicate broad alterations in kidney lipid composition and metabolism following chronic real-world PM2.5 exposure, characterized by changes in membrane phospholipids, particularly PE and ether-linked PE, alongside alterations in glycosphingolipids, neutral storage lipids, and acylcarnitines. These findings are consistent with the transcriptional enrichment of fatty acid metabolism-related pathways and resemble lipid metabolic changes previously described in aging kidneys and CKD (45, 46).

### 3.4 Chronic PM2.5 exposure is associated with enrichment of PPARα–peroxisomal lipid metabolic programs

Given the pronounced lipid accumulation and alterations in membrane lipid composition following chronic PM2.5 exposure, together with the lipid metabolic signatures identified by integrated multi-omics analysis, we next investigated the transcriptional pathways associated with lipid metabolism. KEGG enrichment analysis of upregulated genes identified several metabolic pathways including peroxisome-related processes (**Figure 4A**). GSEA from Reactome Pathway Database also revealed enrichment of peroxisomal lipid metabolism (NES = 2.25, *Padj* = 0.0015; **Figure 4B**) and peroxisomal protein import (**Figure 4C**; NES = 1.93, *Padj* = 0.0058), which is required for the delivery of cytosolic enzymes into peroxisomes and maintenance of peroxisomal metabolic function (47).

**Figure 4.**
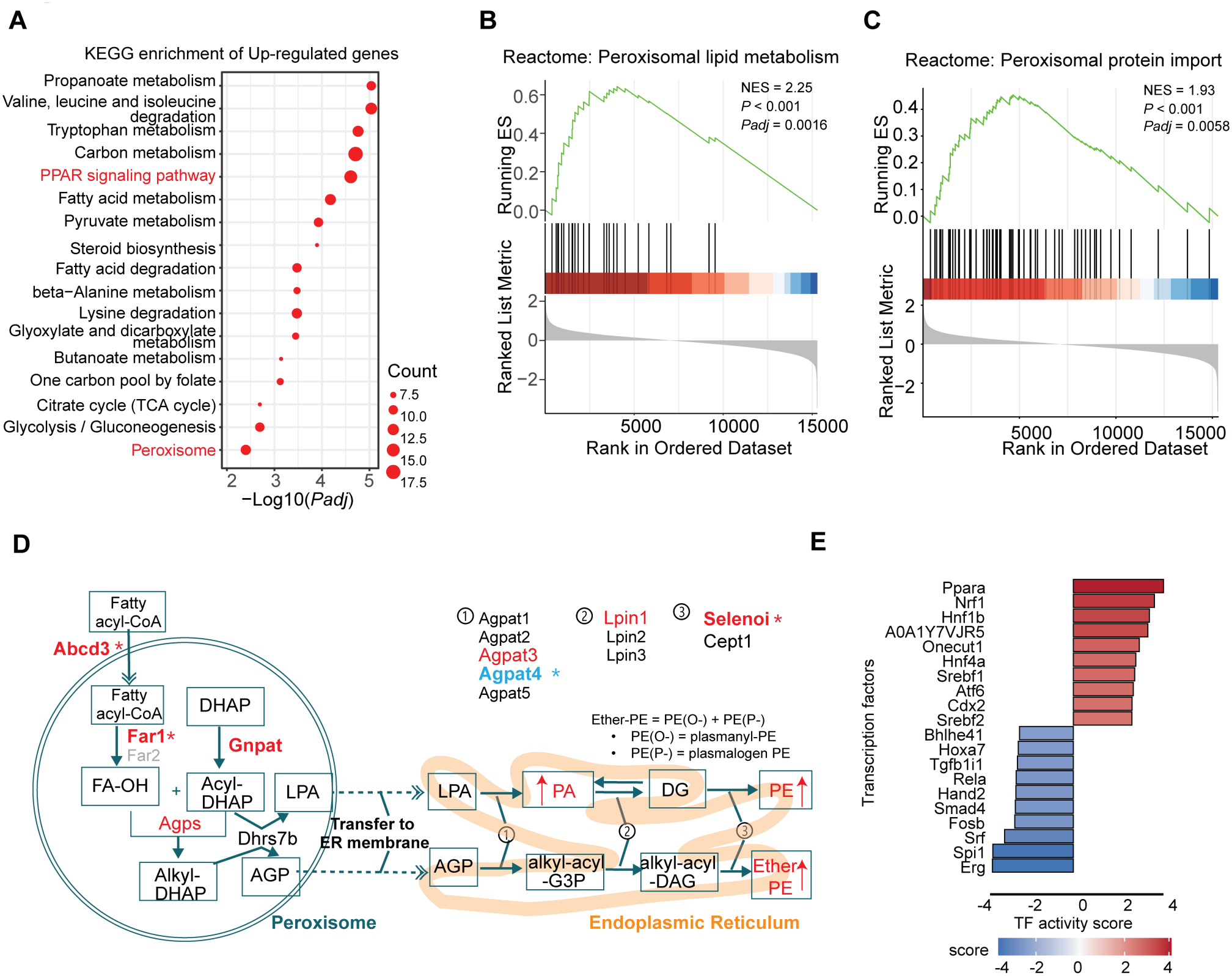
Chronic PM2.5 exposure is associated with enrichment of PPARα–peroxisomal lipid metabolic programs. **(A)** KEGG enrichment analysis of upregulated genes in PM2.5-exposed kidneys compared with FA. Dot size represented gene count; red labels indicated the PPAR and peroxisome signaling pathway. **(B, C)** Gene set enrichment analysis (GSEA) of peroxisomal lipid metabolism from Reactome Pathway Database (B) and the peroxisomal protein import (C). The curve shows the running enrichment score and vertical ticks mark the positions of gene set members in the ranked gene list. NES, normalised enrichment score. **(D)** Schematic of lipid metabolic pathways implicated by transcriptomic and lipidomic changes in PM2.5-exposed kidneys compared with FA controls, including peroxisomal PE and ether-phospholipid (Ether-PE) synthesis, glycerophospholipid metabolism in the endoplasmic reticulum, and the sphingolipid pathway. Red lipid abbreviations indicated significantly altered lipid class abundance in PM2.5-exposed kidneys relative to FA, and arrows next to lipid names indicated the direction of change. For genes, red indicated upregulation and blue indicated downregulation; normal font denoted *P <* 0.05, bold denoted adjusted *P <* 0.05, and bold with an asterisk denoted genes meeting the differentially expressed gene (DEG) criteria (adjusted *P <* 0.05 and |log_2_FC| > 0.5). Black text indicated no significant change (*P ≥* 0.05). **(E)** Bar plot of predicted transcription factor (TF) activity scores in PM2.5-exposed kidneys relative to FA controls, inferred from whole-transcriptome data using decoupleR. Red and blue bars indicated transcription factors with higher and lower predicted activity, respectively, in PM2.5-exposed kidneys.

Given the role of peroxisomes in ether-linked phospholipid biosynthesis, we further examined transcriptional changes in pathways connecting peroxisomal and endoplasmic reticulum lipid metabolism. Pathway mapping highlighted changes in genes involved in ether-lipid biosynthesis, including *Far1, Gnpat,* and *Agps*, as well as genes involved in glycerophospholipid metabolism, including *Agpat3, Agpat4,* and *Lpin1* (**Figure 4D**). Together with the increased abundance of PE and ether-linked PE species (Figure 3C), these findings suggest alterations in peroxisome-associated lipid metabolism and membrane phospholipid remodeling.

To identify transcriptional regulators potentially associated with these responses, we inferred TF activity from transcriptome-wide expression profiles (**Figure 4E**). Peroxisome proliferator-activated receptor alpha (PPARα), a well-known regulator of peroxisomal lipid metabolism, exhibited the highest inferred positive activity score among the transcription factors analyzed, consistent with the enrichment of the PPAR signaling pathway observed in the KEGG analysis (Figure 4A). Pathview visualization of gene-level log_2_ fold changes showed increased expression of *Ppara* and of genes involved in fatty-acid uptake and transport (*Cd36, Slc27a2*), fatty-acid oxidation (*Acox1, Ehhadh, Cyp4a10/Cyp4a14*), and lipid synthesis and desaturation (*Me1, Scd1, Fads2*) in PM2.5-exposed kidneys (**Supplementary Figure S4A**). GSEA of a curated PPARα target gene set (SANDERSON_PPARA_TARGETS, MM1321) (48) showed enrichment toward the top of the ranked gene list (NES = 1.61, *P* = 0.028; **Supplementary Figure S4B**), supporting coordinated upregulation of PPARα-associated target genes. Together, these findings suggest that chronic PM2.5 exposure is associated with a PPARα-linked transcriptional response involving peroxisomal fatty acid metabolism and peroxisome–ER phospholipid biosynthesis, alongside lipid accumulation and altered membrane lipid composition in the kidney.

### 3.5 Chronic PM2.5 exposure is associated with mitochondrial abnormalities, downregulation of oxidative phosphorylation, and altered energy metabolism in the kidney

Peroxisomes, ER and mitochondria are closely interconnected in fatty acid metabolism and in kidney disease (49–51). We therefore next investigated whether the lipid accumulation and altered lipid-handling pathways were accompanied by altered mitochondrial metabolism. Gene Ontology–Biological Process (GO-BP) enrichment analysis showed that downregulated DEGs were enriched in translational and mitochondrial energy-related processes (**Figure 5A**). Multiple downregulated pathways related to mitochondrial ATP production, including oxidative phosphorylation, aerobic respiration and ATP biosynthesis, were consistent with reduced expression of genes involved in mitochondrial bioenergetics. TEM analysis of proximal tubule mitochondria revealed mitochondrial swelling and electron-dense intramitochondrial deposits, consistent with altered mitochondrial morphology, distinctive of injury (9) (**Figure 5B**). GO-CC enrichment of downregulated genes associated with mitochondrial respiratory chain complexes, specifically respiratory chain complexes, including complex I/NADH dehydrogenase (**Figure 5C**). To further visualize these transcriptional changes, Pathview was used to display gene-level log_2_ fold changes within the KEGG oxidative phosphorylation pathway (**Supplementary Figure S5A**). This analysis revealed broad downregulation of genes encoding electron transport chain subunits, particularly genes encoding mitochondrial Complex I subunits, including multiple members of the *Ndufa, Ndufb, Ndufs* and *Ndufv* families.

**Figure 5.**
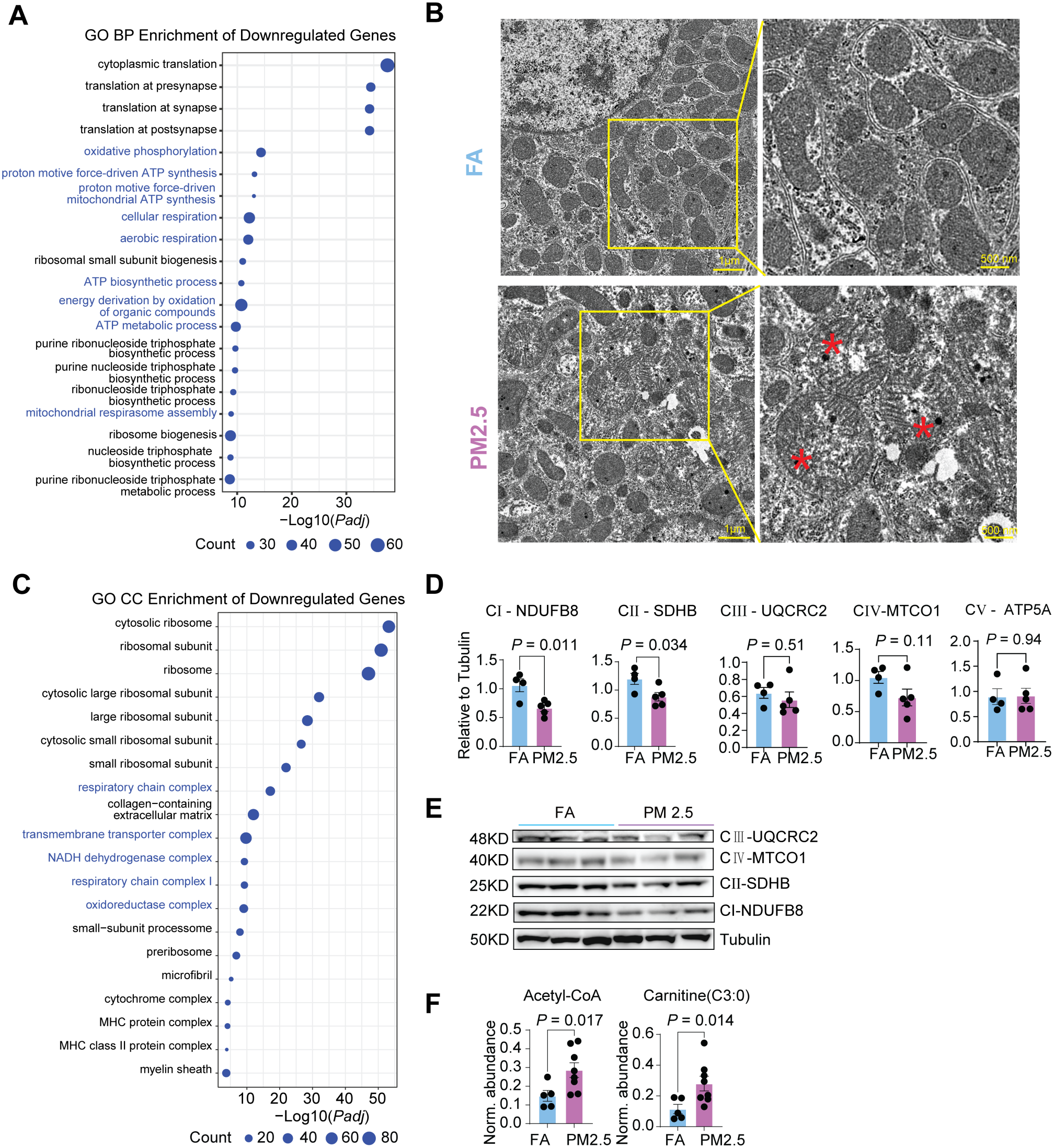
Chronic PM2.5 exposure suppresses renal mitochondrial oxidative phosphorylation and remodels energy metabolism. **(A)** Gene Ontology–Biological Process (GO-BP) enrichment analysis of downregulated genes. Dot size represents gene count. Blue labels indicated pathways related to ATP synthesis. **(B)** Representative transmission electron microscopy (TEM) images of proximal tubular mitochondria. Red stars indicate abnormal mitochondria. **(C)** Gene Ontology–Cellular Component (GO-CC) enrichment analysis of downregulated genes. Dot size represents gene count. Blue labels indicated pathways related to electron transport chain complex terms. **(D)** Quantification of mitochondrial respiratory chain complex subunits (NDUFB8, Complex I; SDHB, Complex II; UQCRC2, Complex III; MTCO1, Complex IV; ATP5A, Complex V), normalised to tubulin, in FA and PM2.5-exposed kidneys. Data were analysed by unpaired t-test. **(E)** Representative immunoblot. Blots from the remaining runs are shown in Supplementary Fig. S5B–C. Tubulin was used as a loading control. **(F)** Normalised abundance of acetyl-CoA and propionylcarnitine (C3:0) in FA and PM2.5-exposed kidneys. Data were analyzed by unpaired t-test.

To validate the transcriptional changes, we assessed mitochondrial respiratory-chain proteins. Complex I (NDUFB8, *P* = 0.011) and Complex II (SDHB, *P* = 0.034) levels were significantly lower in PM2.5-exposed kidneys than in FA controls, whereas Complexes III, IV and V did not differ between groups (**Figure 5D–E; Supplementary Figure S5B–C**).

Metabolomic analysis further revealed increased levels of propionylcarnitine (C3:0, *P* = 0.014) and acetyl-CoA (*P* = 0.017) in PM2.5-exposed kidneys (**Figure 5F**), accompanied by an increased abundance of acylcarnitines (ACs) detected by lipidomics (Supplementary Figure S3C). Together, these findings are consistent with altered mitochondrial substrate handling and accumulation of metabolic intermediates.

### 3.6 PM2.5 suppresses translation and enhances cellular stress-response programs

In addition to mitochondrial and metabolic alterations, we also observed broad downregulation of translation-related transcriptional programs. Cytoplasmic translation and ribosome biogenesis were enriched among downregulated genes (Figure 5A,C), consistent with the negative enrichment of the Eukaryotic Translation Initiation and Translation pathways from Reactome Pathway Database (**Figure 6A,B**). Similarly, GO enrichment analysis of DIABLO-selected genes with lower expression in the PM2.5 group revealed enrichment of translation- and ribosome biogenesis-related processes (Figure 2D).

**Figure 6.**
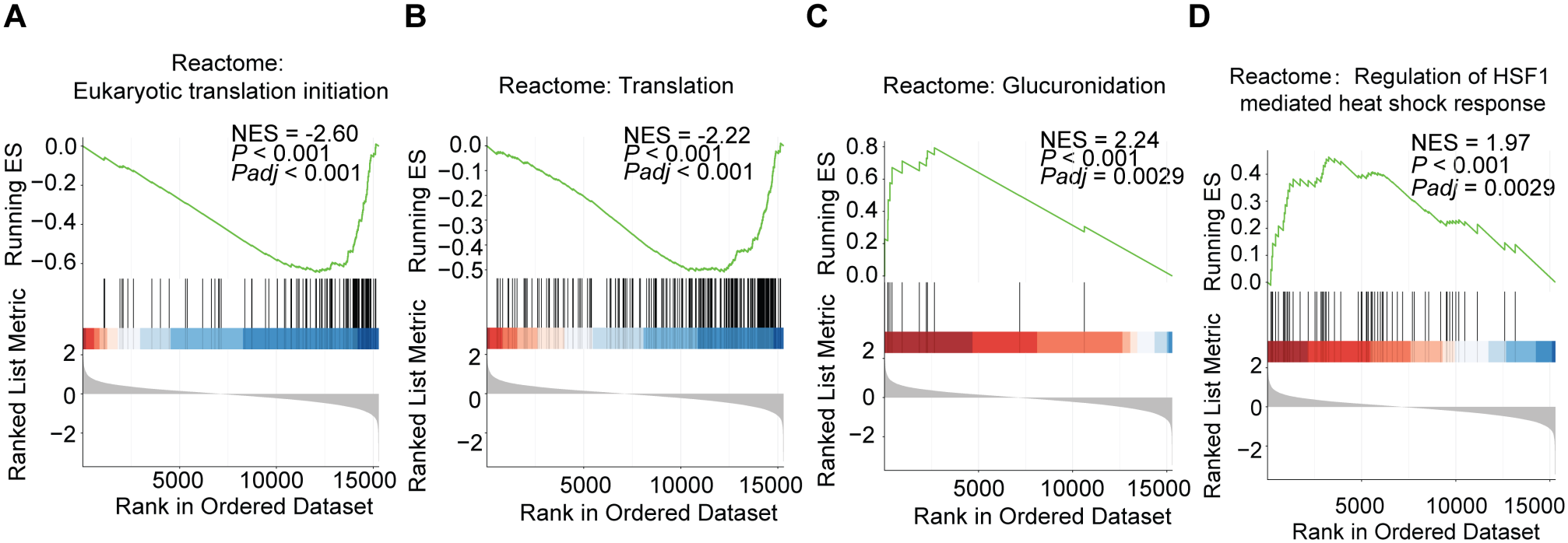
Altered translation, detoxification, and proteostasis-related transcriptional programs following chronic PM2.5 exposure. **(A,B)** Gene set enrichment analysis (GSEA) of the Eukaryotic Translation Initiation (A) and Translation (B) from Reactome Pathway Database. The curve shows the running enrichment score and vertical ticks mark the positions of gene set members in the ranked gene list. NES, normalised enrichment score. **(C, D)** Gene set enrichment analysis (GSEA) of the glucuronidation (C) and the regulation of HSF1-mediated heat-shock response (D) from Reactome Pathway Database. The curve shows the running enrichment score and vertical ticks mark the positions of gene set members in the ranked gene list. NES, normalised enrichment score.

We next explored transcriptional programs associated with cellular stress responses. Within the Hallmark transcriptomic block of the DIABLO model, xenobiotic metabolism was associated with the PM2.5-exposed group (Supplementary Figure S2A,B). Consistently, GSEA of Reactome Pathway Database showed positive enrichment of glucuronidation (**Figure 6C**) and the HSF1-mediated heat shock response (**Figure 6D**), suggesting coordinated transcriptional changes involving detoxification and proteostasis. Metabolomic profiling further revealed increased levels of carnosine, a dipeptide with reported antioxidant and reactive carbonyl-scavenging properties, in PM2.5-exposed kidneys (**Supplementary Figure S6**). Of note, carnosine was consistently selected in both the Hallmark pathway-level and individual gene-level DIABLO analyses, exhibiting the highest positive loading associated with the PM2.5-exposed group among the selected metabolomic features in both models (Figure 2B, Supplementary Figure S2A). In parallel, KEGG enrichment analysis of upregulated genes also identified enrichment of β-alanine metabolism (Figure 4A), a pathway associated with carnosine metabolism. Given the antioxidant and reactive carbonyl-buffering properties of carnosine, these findings may reflect additional metabolic responses to prolonged PM2.5 exposure.

Together, chronic PM2.5 exposure is accompanied by broader cellular stress-response, characterized by suppression of translation-related programs and enrichment of detoxification/xenobiotic metabolism and proteostasis-associated pathways.

## 4 Discussion

The exposome encompasses the totality of environmental exposures accumulated from conception onwards, together with the biological responses they elicit (52). Its defining feature is duration: most exposures are low in intensity but act continuously, so their consequences emerge over years rather than days. Experimental models have rarely reproduced this, applying short, concentrated exposures or beginning exposure in animals that are already old, and therefore capturing the response to a challenge rather than the effect of living within a polluted environment. The kidney is increasingly recognized as a target of air pollution (19) and serves as an important organ for studying cumulative exposure. It receives a fifth of cardiac output and is the principal route through which circulating xenobiotics are concentrated, metabolised, and excreted, yet the changes at tissue level as consequence of PM2.5 exposure sustained over time have not previously been described. Here we exposed mice to real-world ambient PM2.5 for 18 months, spanning early adulthood to old age, and combined functional assessment of the kidney with AI-based Pathomics with transcriptomic, lipidomic, and metabolomic profiling. We observed a decline in kidney function accompanied by tubular size increase. Integrated multi-omics analysis identified a PM2.5-associated molecular signature linking tubular morphometric alterations to lipid metabolism and cellular stress-response. Further analysis of individual omics layers revealed membrane lipid remodeling, enrichment of peroxisome- and PPARα-associated lipid metabolic pathways, reduced mitochondrial metabolism, and enrichment of detoxification and proteostasis programs. Collectively, these findings - indicate that long-term PM2.5 exposure is associated with structural and molecular alterations in the kidney, driven mainly by metabolic remodeling and cellular stress responses, with little evidence of conventional inflammatory or fibrotic injury.

The duration and level of exposure make these findings relevant to populations living in areas where air quality guidelines are frequently exceeded under current guidelines. The 2021 WHO guidelines recommend an annual mean PM2.5 concentration of 5 µg/m³ and a 24-hour mean of 15 µg/m³. Global modelling estimates indicate that more than 90% of the world’s population is exposed to annual concentrations above the annual guideline (53, 54). The exposure conditions in the present study reflected this reality. Over the 18-month exposure period, 37.7% of days exceeded the 24-hour guideline value of 15 µg/m³, against a guideline framed to permit exceedance on only 3–4 days per year. Previous epidemiological studies have associated long-term PM2.5 exposure with adverse kidney outcomes, including incident CKD, disease progression, and increased mortality among patients with established kidney disease (10, 15, 55, 56). Moreover, in our recent study conducted in São Paulo, Brazil, we demonstrated an association between chronic PM2.5 exposure and an increased risk of hospitalization for kidney diseases, with differences according to age, sex, and type of kidney disease (57). Notably, elderly men exhibited greater relative risks under conditions of prolonged exposure to high PM2.5 concentrations. Although the structural and molecular alterations observed in our study may initially reflect adaptive responses to chronic environmental exposure, they may also contribute to increased local vulnerability, potentially predisposing the kidney to disease development or aggravating pre-existing conditions. These findings may therefore provide biological insights into the associations between chronic PM2.5 exposure and adverse kidney outcomes observed in epidemiological studies.

A central question in life-course exposomics is when the consequences of cumulative exposure become detectable and which measurements can reveal them. In the present study, morphological and molecular alterations were observed after 18 months of PM2.5 exposure, despite the absence of significant changes in urinary injury biomarkers or proteinuria. Interestingly, plasma creatinine was significantly elevated in PM2.5-exposed mice, whereas cystatin C showed a numerical increase that did not reach statistical significance. Together with the observed morphological alterations, these findings suggest a modest impairment of kidney function. We previously reported that six months of exposure under the same experimental conditions did not produce pronounced changes in plasma creatinine levels or kidney histopathology(9). Although the two exposure durations were examined in separate experiments and therefore do not define a temporal trajectory, together they are consistent with kidney alterations becoming more apparent with cumulative exposure. The observed functional changes may partly reflect alterations in glomerular structure, including reduced endothelial fenestration and the presence of hyaline pseudo-thrombi in a subset of PM2.5-exposed animals. Additionally, the glomerular enlargement identified by pathomics may reflect structural remodeling, potentially compensatory in nature, although its functional significance remains unclear.

Beyond the glomerular compartment, pathomics analysis also revealed an increased tubular area fraction accompanied by a decreased interstitial area fraction, potentially reflecting tubular hypertrophy. Consistently, integrative multi-omics analysis further identified increased tubular diameter and area as the most prominent PM2.5-associated morphological alterations. The reduced interstitial area may partly reflect the relative expansion of the tubular compartment. Among the tubular segments, the proximal tubules are particularly vulnerable to PM2.5-associated renal injury due to their high metabolic demands and extensive involvement in the transport and reabsorption of solutes, including potentially nephrotoxic compounds (21, 58). Previous experimental studies have demonstrated that PM2.5 exposure can induce mitochondrial damage in proximal tubular epithelial cells, accompanied by oxidative stress and other cellular injury responses (59–62). In our study, mitochondrial damage was evident, but neither transcriptional signatures of oxidative stress, inflammation, or fibrosis nor histological evidence of fibrosis or macrophage infiltration were detected. Instead, transcriptomic analysis implicated fatty acid metabolism pathways, lipidomic profiling revealed broad lipid remodeling, and TEM showed lipid accumulation in proximal tubular epithelial cells. Lipid accumulation was also observed in our previous study examining six months of ambient PM2.5 exposure following AKI (9). These data are consistent with the possibility that altered lipid handling is a recurring feature of PM2.5-associated kidney damage across different experimental settings. Given the reported link between tubular mitochondrial dysfunction and intracellular lipid accumulation (63), these results raise the possibility that impaired mitochondrial substrate oxidation contributes to altered lipid handling. The accumulation of acylcarnitines, acetyl-CoA, and TG species observed in our study has been reported in CKD and is consistent with altered mitochondrial substrate utilization and dysregulated fatty acid metabolism (45, 64). Alterations in kidney lipid composition have also been described during aging, including changes in glycerophospholipids, sphingolipids, and neutral lipids, similar to our findings. More recently, age-associated accumulation of neutral lipids, including TG, has been reported in male mouse kidneys (45, 65). These observations suggest that chronic PM2.5 exposure may affect lipid metabolic processes that are also altered during kidney aging, although the specific lipidomic signature may differ from that of physiological aging.

The peroxisome–PPARα-associated response may represent a compensatory adaptation. PPARα regulates fatty acid uptake and oxidation in proximal tubular cells and promotes the expression of genes involved in peroxisomal fatty acid oxidation (49). Transcriptomic analysis revealed coordinated changes in genes involved in peroxisomal ether-lipid biosynthesis and downstream phosphatidylethanolamine and glycerophospholipid assembly, including *Abcd3, Far1, Gnpat, Agps, Selenoi, Agpat3*, and *Lpin1*(*50, 66–70*). Together with the corresponding changes in membrane lipid species detected by lipidomics, these findings indicate increased membrane lipid synthesis which would fit the morphological phenotype, since enlarged tubular cells require membrane to be rebuilt to maintain surface area and transport capacity (71), and PPARα has been identified as a determinant of proximal tubular cell size and a mediator of compensatory hypertrophy (72). Compensatory hypertrophy of this kind is common in the aging or injured kidney (73–76), but may come at the cost of renal functional reserve, whose depletion both masks injury until considerable damage has accumulated and leaves the kidney more susceptible to further insult (77). Consistent with this, we previously showed that air pollution exposure aggravates renal ischemia–reperfusion-induced acute kidney injury (23). Defining where the limits of this compensation lie, and whether its molecular signature can serve as an early indicator of reduced reserve, therefore becomes important. Because the lipid and peroxisomal changes described above were present while conventional urinary markers remained unchanged, they may offer a route to identifying kidneys under sustained environmental stress before functional decline becomes apparent. The proposed compensatory role of peroxisome–PPARα-associated lipid metabolism remains hypothetical, as it is inferred from transcriptional and lipidomic profiles rather than functionally validated. Genetic or pharmacological inhibition of PPARα signaling, combined with *ex vivo* assessment of mitochondrial respiration, would help determine whether this response is adaptive and whether the reduced respiratory chain subunits – results in impaired mitochondrial bioenergetic function. Our data were obtained in male mice, and whether the same phenotype develops in females remains to be determined.

In conclusion, prolonged exposure to ambient PM2.5 from early adulthood into old age was associated with morphological and coordinated metabolic and cellular stress responses in the kidney. The overlap of these alterations with biological processes implicated in kidney aging, particularly lipid metabolism and mitochondrial bioenergetics, suggests that chronic air pollution exposure may influence pathways relevant to age-associated kidney vulnerability.

## Ethics Approval Statement

All procedures were approved by the Institutional Animal Care and Use Committee (protocol no. 1738/2022) and carried out at the Faculty of Medicine of the University of São Paulo (FMUSP), Brazil.

## Acknowledgments

The authors would like to thank the Core Facility Metabolomics of the Amsterdam UMC (www.cfmetabolomics.nl) for the lipidomic and metabolomic analysis. Additionally, we would like to thank Jeannette Pankras for assistance in EM imaging.

## Author Contributions

AT, LA, JK, and SF designed the experimental strategy, interpreted the results and led the project. AT and PS wrote the manuscript with contribution of all the authors. PS, LUCdC, TRS, CFHW, LB, NC and HB conducted the experiments. AR reviewed and validated the bioinformatics analyses. BVS and FMV performed the lipidomic and metabolomic profiling and data analyses. MARS, IJO, PHNS, JJTHR provided feedback and advice on the manuscript. PB and MS contributed to the pathomics analyses. MdFA established and conceptualized the exposome chamber and provided the elemental and chemical characterization of PM2.5 samples. All authors reviewed, revised, and approved the final version of the manuscript.

## Data Sharing Statement

The data supporting the findings of this study are available within the manuscript and its Supplementary Information. Supplementary material is available online at xxxxxx. RNA-seq raw data and raw read counts generated during this study are publicly available in the Gene Expression Omnibus (GEO; accession number GSExxxxxx). Metabolomics and lipidomics datasets have been deposited in the MetaboLights repository (EMBL-EBI; accession number MTBLSxxxx). Additional data, methodological details, and analysis scripts are available from the corresponding author upon reasonable request.

## Supplementary Materials

**Supplementary Table S1. (separate Word file).** Kidney function parameters measured in metabolic cages.

**Supplementary Table S2. (separate Excel file).** Pathomics quantitative morphometric analysis for compartment-specific blocks.

**Supplementary Table S3. (separate Excel file).** Comprehensive statistical results of transcriptomic, lipidomic, and metabolomic analyses in FA and PM2.5-exposed mice.

**Supplementary Table S4. (separate Excel file).** Selected multi-omics features and corresponding loadings on component 1 of the DIABLO model.

**Supplementary Table S5. (separate Excel file).** Robustness assessment and gene-set characteristics of Hallmark GSVA analysis.

**Supplementary Table S6. (separate Excel file).** Functional enrichment analyses of differentially expressed genes and gene set enrichment analysis following chronic PM2.5 exposure.

## Supplementary Figures

**Supplementary Figure S1.**
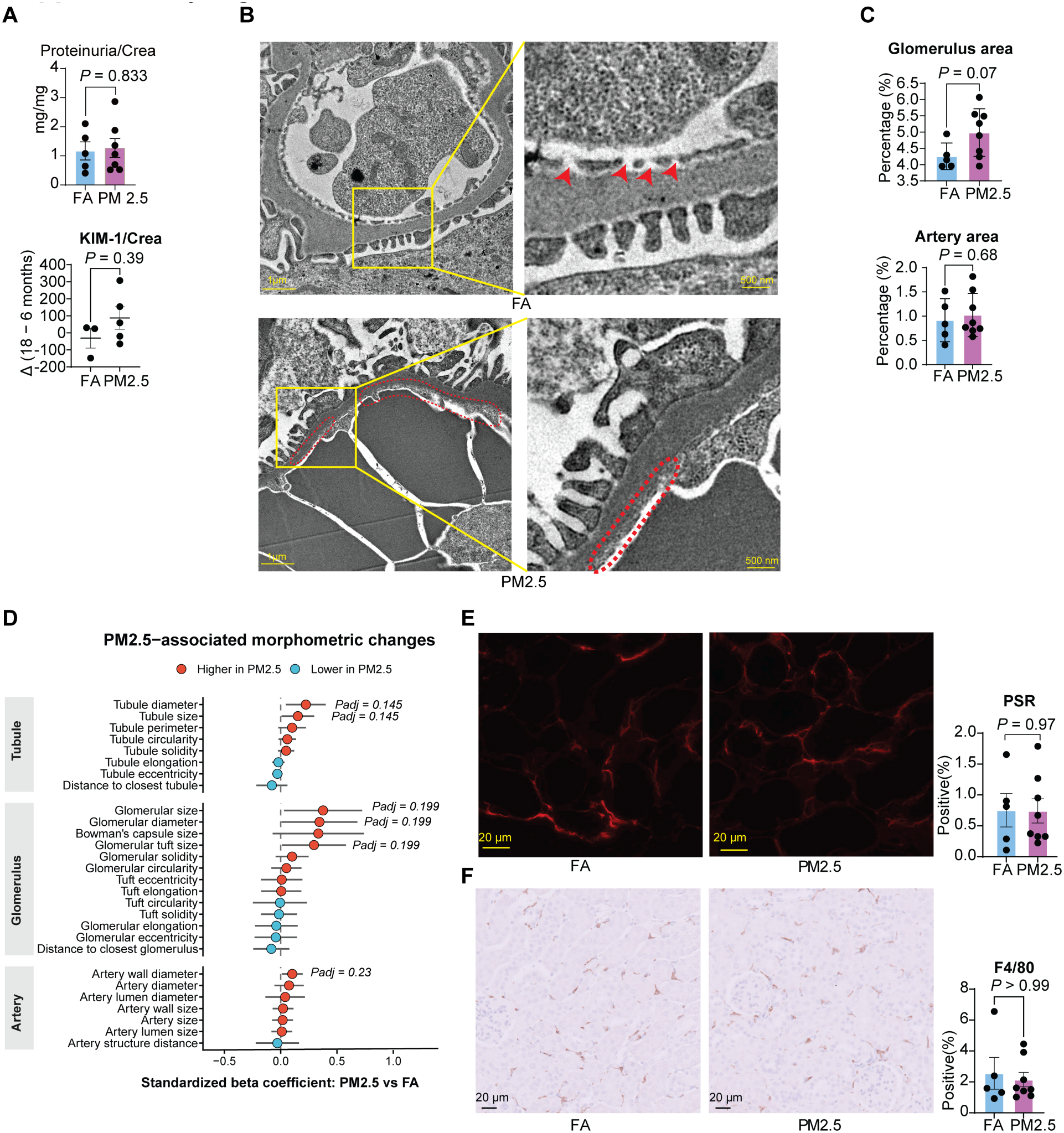
Assessment of renal injury and structural alterations following chronic PM2.5 exposure. **(A)** Urinary protein-to-creatinine ratio at the 18-month endpoint and changes in urinary kidney injury molecule-1 (KIM-1)-to-creatinine ratio from 6 to 18 months in filtered air (FA) and PM2.5-exposed mice. Comparisons between FA and PM2.5-exposed mice were analyzed using unpaired t-tests. **(B)** Representative transmission electron microscopy images of the glomerular filtration barrier in FA and PM2.5-exposed mice. Yellow boxes indicate enlarged regions, red arrowheads indicate endothelial fenestrations, and red dashed boxes highlight areas of endothelial fenestration loss in PM2.5-exposed mice. **(C)** Quantification of glomerulus area and artery area percentage from pathomics analysis. Data were analysed by unpaired t-test. **(D)** Forest plot of PM2.5-associated morphometric changes across tubular, glomerular, and arterial compartments, identified by pathomics analysis. Standardized β coefficients (with 95% CI) represented the effect of PM2.5 exposure relative to FA; red indicated higher and blue indicated lower values in PM2.5-exposed mice. Adjusted P values (Padj, Benjamini–Hochberg) < 0.25 were considered exploratory and were labeled where applicable. **(E)** Representative images of PSR staining and quantification of the PSR-positive area; statistical comparisons were performed using a t-test. **(F)** Representative images of F4/80 staining and quantification of the F4/80-positive area; statistical comparisons were performed using the Mann–Whitney tests.

**Supplementary Figure S2.**
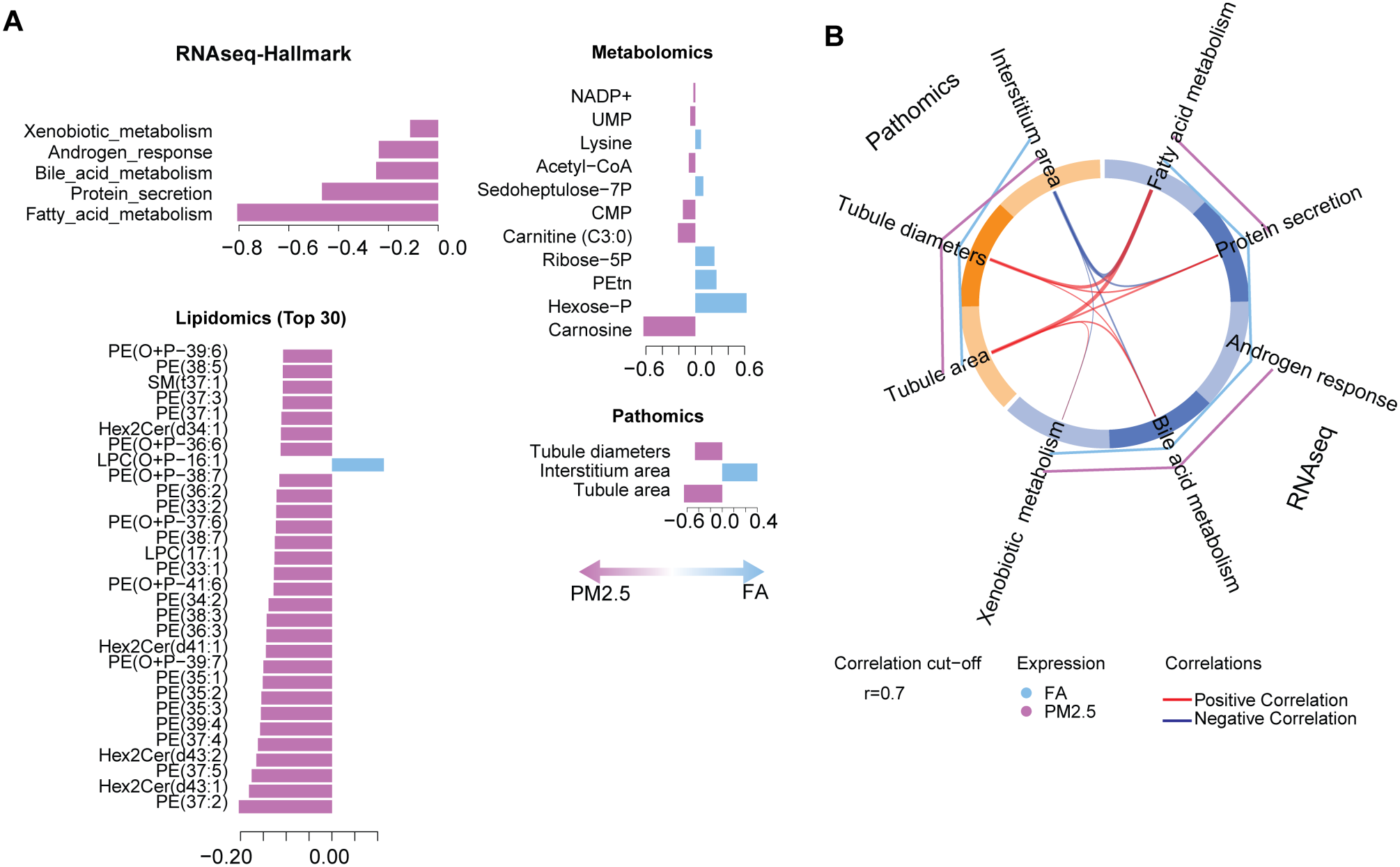
Exploratory DIABLO analysis reveals multi-omics features and cross-block correlations associated with chronic PM2.5 exposure. **(A)** Feature loadings on component 1 of the exploratory DIABLO model integrating Hallmark pathway-level transcriptomics, individual lipid species, metabolites, and renal pathomics features. The top 30 lipid species ranked by absolute loading values are shown. Positive and negative loadings indicate associations with the filtered air (FA) and PM2.5-exposed groups, respectively, as indicated by the color coding. **(B)** Circos plot (cutoff: *|r| ≥* 0.7) showing positive and negative correlations, denoted by red and blue lines, respectively, between metabolomics and pathomics. Line thickness is proportional to the correlation coefficient.

**Supplementary Figure S3.**
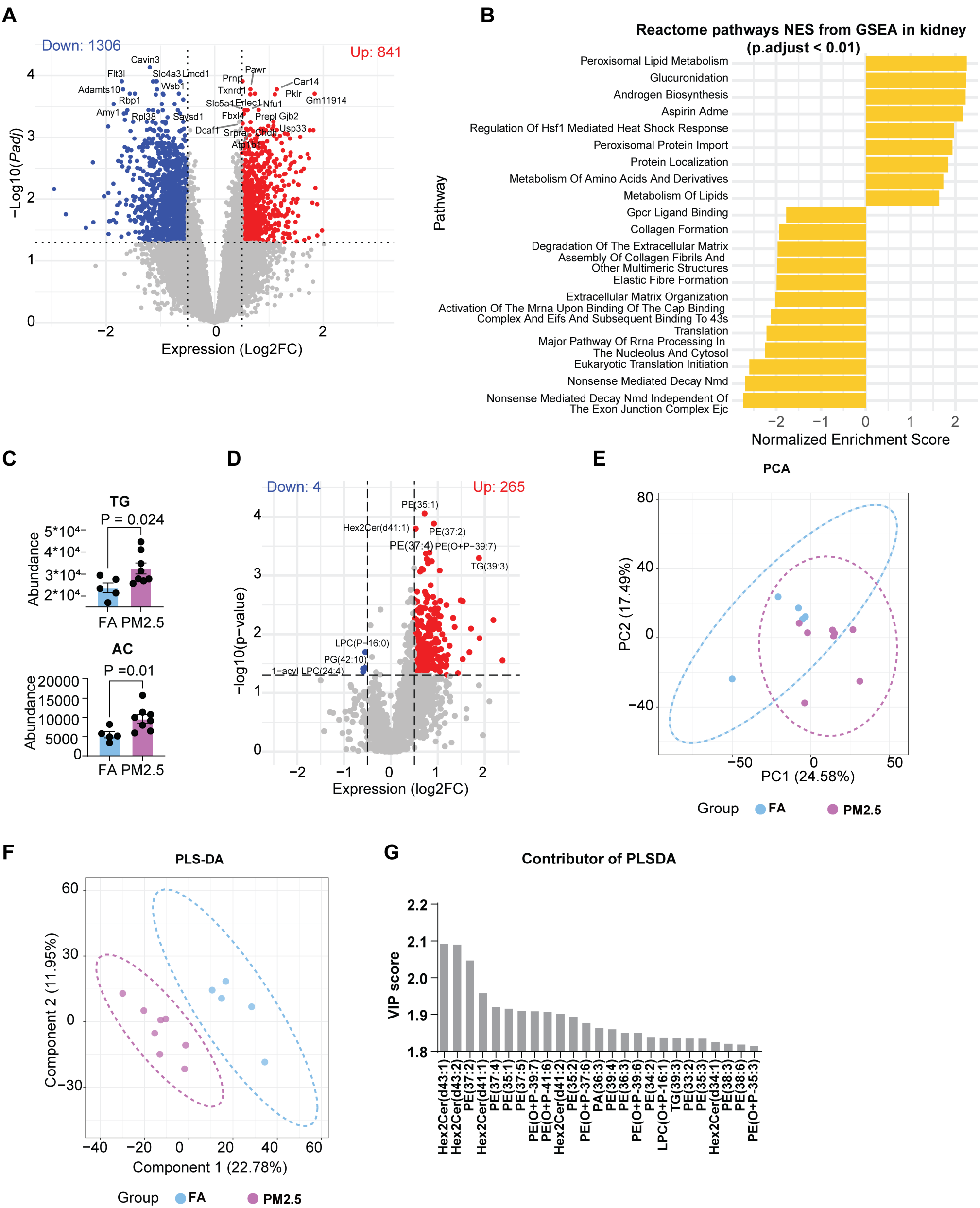
Transcriptomic pathway enrichment and lipidomic profiling of FA and PM2.5-exposed kidneys. **(A)** Volcano plot of differentially expressed genes in PM2.5-exposed kidneys compared with filtered air (FA) at 18 months. Each dot represented an individual gene; blue and red indicated significantly downregulated (*n* = 1,306) and upregulated (*n* = 841) genes, respectively, and gray indicated non-significant genes. The horizontal dashed line indicated the adjusted P value threshold (*P*_adj_ = 0.05), and the vertical dashed lines indicated the log_2_ fold-change thresholds (log_2_FC = *±*0.5) used to define differentially expressed genes. **(B)** Gene set enrichment analysis (GSEA) of the Reactome database based on renal RNA-seq data comparing PM2.5-exposed kidneys with filtered air (FA) controls. Pathways with adjusted *P <* 0.01 are shown. Bars indicate normalized enrichment scores (NES). **(C)** Lipidomics class-level analysis in PM2.5-exposed kidneys compared with filtered air (FA), including triacylglycerol (TG) and acylcarnitine (AC). Data were analyzed using an unpaired t-test. **(D)** Volcano plot of differentially expressed lipids in PM2.5-exposed kidneys compared with FA at 18 months. Each dot represented an individual lipid; blue and red indicated significantly downregulated (*n* = 4) and upregulated (*n* = 265) lipids, respectively, and gray indicated non-significant lipids. The horizontal dashed line indicated the P value threshold (*P* = 0.05), and the vertical dashed lines indicated the log_2_ fold-change thresholds (log_2_FC = *±*0.5) used to define differentially expressed lipids. **(E)** Principal component analysis (PCA) score plot of lipidomic profiles from FA and PM2.5-exposed kidneys. PC1 and PC2 explained 24.58% and 17.49% of the lipidomic variation, respectively. Dashed ellipses indicate 95% confidence regions. **(F)** Partial least-squares discriminant analysis (PLS-DA) score plot showing separation between FA and PM2.5-exposed kidneys based on lipidomic profiles. Component 1 and component 2 explained 22.78% and 11.95% of the lipidomic variation, respectively. Dashed ellipses indicate 95% confidence regions. **(G)** Variable Importance in Projection (VIP) scores identifying the top lipid species contributing to group discrimination in the PLS-DA model. Lipids with higher VIP scores represented the variables driving class separation.

**Supplementary Figure S4.**
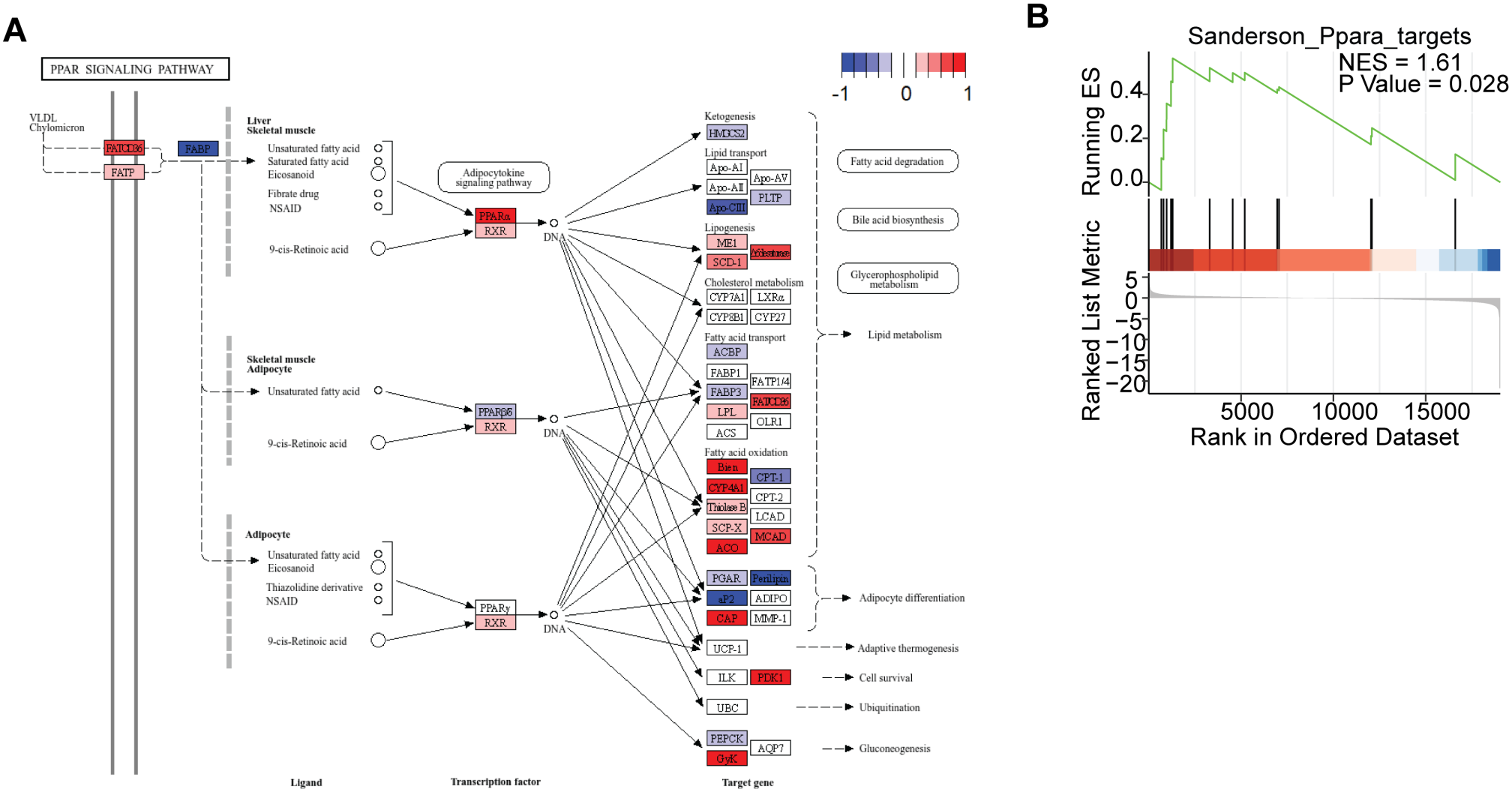
PM2.5 exposure is associated with altered lipid remodeling and PPAR-related metabolic remodeling in kidneys. **(A)** KEGG PPAR signaling pathway showing differentially expressed genes in PM2.5-exposed kidneys compared with FA controls, visualized using Pathview. Red and blue boxes indicated upregulated and downregulated genes, respectively, with color intensity representing log_2_ fold change. **(B)** Gene Set Enrichment Analysis (GSEA) plot for the Sanderson Ppara target gene set. The green line represented the enrichment score, and black vertical ticks indicated the positions of pathway genes in the ranked gene list. Statistical metrics for the pathway were shown at right.

**Supplementary Figure S5.**
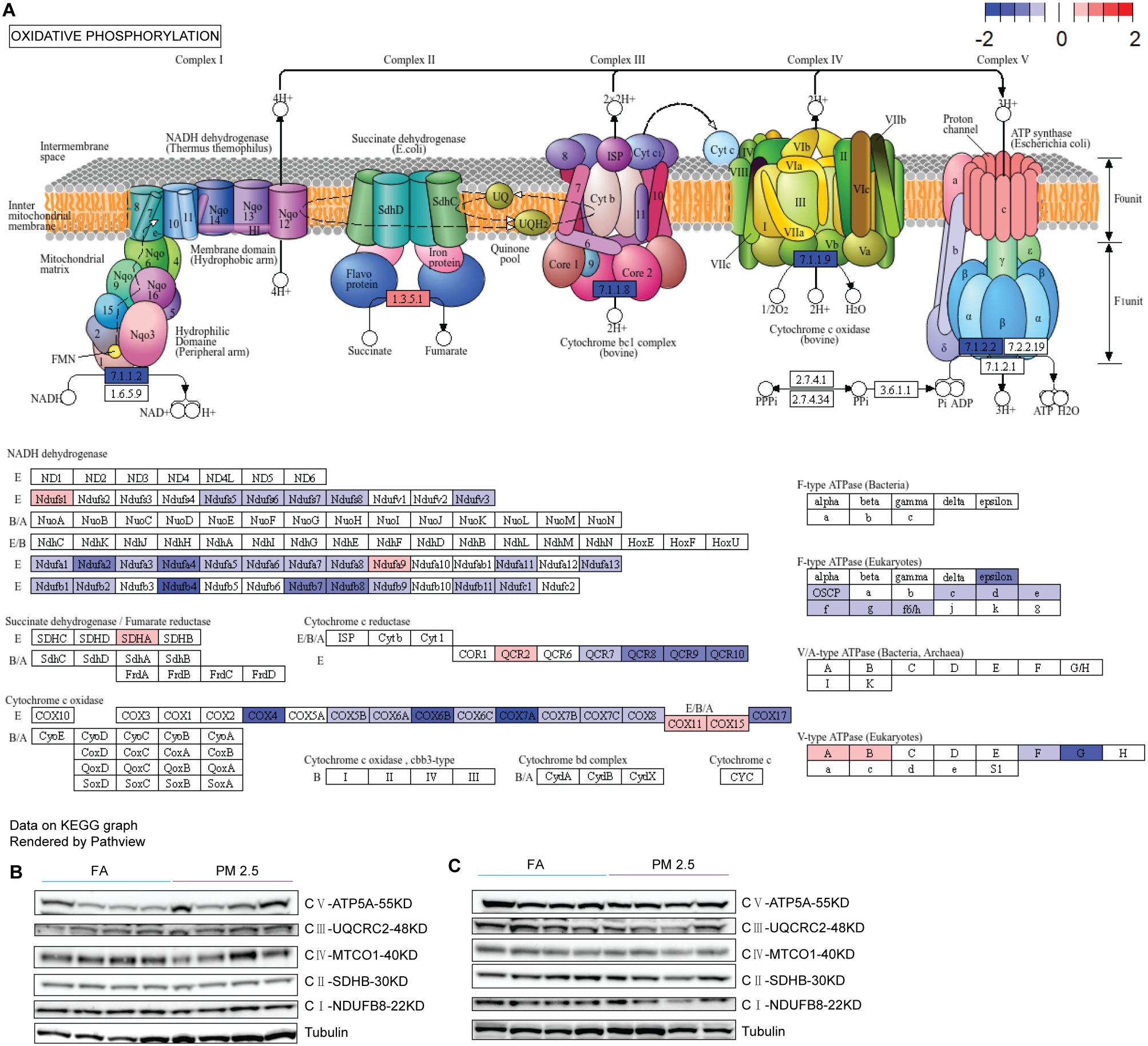
KEGG pathway visualization of oxidative phosphorylation-related transcriptomic changes in PM2.5-exposed kidneys. **(A)** KEGG oxidative phosphorylation pathway showing differentially expressed genes in PM2.5-exposed kidneys compared with filtered air (FA) controls. The pathway was visualized using Pathview. Red and blue boxes indicate upregulated and downregulated genes, respectively, in PM2.5-exposed kidneys, with color intensity representing log_2_ fold change. Genes encoding components of mitochondrial respiratory chain complexes I–V are shown across the pathway. **(B, C)** Immunoblots of mitochondrial respiratory chain complexes from two additional runs. Membranes were stripped and reprobed for tubulin.

**Supplementary Figure S6.**
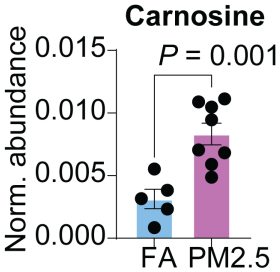
Chronic PM2.5 exposure increases renal carnosine abundance. Normalised abundance of Carnosine in FA and PM2.5-exposed kidneys. Data were analysed by unpaired t-test.

## References

[1] T. Pandics, D. Major, V. Fazekas-Pongor, et al. ‘Exposome and unhealthy aging: environmental drivers from air pollution to occupational exposures’. In: Geroscience 45.6 (2023), pp. 3381–3408.

[2] L. D. Juarez, A. Kulczycki, G. R. Oates, et al. ‘Air Pollution Within the Public Health Exposome Framework: Impacts on Cardiovascular Health’. In: Curr Epidemiol Rep 13.1 (2026), p. 13.

[3] Z. Yu, S. Kress, N. Blay, et al. ‘External exposome and incident asthma across the life course in 14 European cohorts: a prospective analysis within the EXPANSE project’. In: Lancet Reg Health Eur 54 (2025), p. 101314.

[4] Y. F. Xing, Y. H. Xu, M. H. Shi and Y. X. Lian. ‘The impact of PM2.5 on the human respiratory system’. In: J Thorac Dis 8.1 (2016), E69–74.

[5] S. Basith, B. Manavalan, T. H. Shin, et al. ‘The Impact of Fine Particulate Matter 2.5 on the Cardiovascular System: A Review of the Invisible Killer’. In: Nanomaterials (Basel) 12.15 (2022).

[6] M. Wang, R. Y. Kim, M. R. J. Kohonen-Corish, et al. ‘Particulate matter air pollution as a cause of lung cancer: epidemiological and experimental evidence’. In: Br J Cancer 132.11 (2025), pp. 986–996.

[7] L. Rasking, K. Vanbrabant, H. Bove, et al. ‘Adverse Effects of fine particulate matter on human kidney functioning: a systematic review’. In: Environ Health 21.1 (2022), p. 24.

[8] B. Afsar, R. Elsurer Afsar, A. Kanbay, et al. ‘Air pollution and kidney disease: review of current evidence’. In: Clin Kidney J 12.1 (2019), pp. 19–32.

[9] Peiqi Sun, Antonio Carlos Parra, Talita Rojas Sanches et al. ‘Chronic exposure to low-concentration urban PM2.5 accelerates maladaptive repair after ischemic injury via mitochondrial dysfunction and lysosomal stress’. In: bioRxiv (2026), p. 2026.03.11.711056.

[10] B. Bowe, Y. Xie, T. Li, et al. ‘Particulate Matter Air Pollution and the Risk of Incident CKD and Progression to ESRD’. In: J Am Soc Nephrol 29.1 (2018), pp. 218–230.

[11] R. Li, K. Wang, M. Li, et al. ‘Association between ambient air pollution and renal function indicators: A comprehensive systematic review and meta-analysis’. In: Environ Res 286.Pt 2 (2025), p. 122841.

[12] K. Kilbo Edlund, Y. Xu, E. M. Andersson, et al. ‘Long-term ambient air pollution exposure and renal function and biomarkers of renal disease’. In: Environ Health 23.1 (2024), p. 67.

[13] B. Bowe, E. Artimovich, Y. Xie, et al. ‘The global and national burden of chronic kidney disease attributable to ambient fine particulate matter air pollution: a modelling study’. In: BMJ Glob Health 5.3 (2020), e002063.

[14] J. Jung, J. Y. Park, Y. C. Kim, et al. ‘Effects of air pollution on mortality of patients with chronic kidney disease: A large observational cohort study’. In: Sci Total Environ 786 (2021), p. 147471.

[15] J. Ran, A. Yang, S. Sun, et al. ‘Long-Term Exposure to Ambient Fine Particulate Matter and Mortality From Renal Failure: A Retrospective Cohort Study in Hong Kong, China’. In: Am J Epidemiol 189.6 (2020), pp. 602–612.

[16] B. Bowe, Y. Xie, Y. Yan, H. Xian and Z. Al-Aly. ‘Diabetes Minimally Mediated the Association Between PM(2.5) Air Pollution and Kidney Outcomes’. In: Sci Rep 10.1 (2020), p. 4586.

[17] S. Zhang, Y. Liu, J. Qi, et al. ‘Accelerated aging as a mediator of the association between co-exposure to multiple air pollutants and risk of chronic kidney disease’. In: Ecotoxicol Environ Saf 290 (2025), p. 117582.

[18] N. D. Saenen, H. Bove, C. Steuwe et al. ‘Children’s Urinary Environmental Carbon Load. A Novel Marker Reflecting Residential Ambient Air Pollution Exposure?’ In: Am J Respir Crit Care Med 196.7 (2017), pp. 873–881.

[19] Leen Rasking, Priyanka Koshy, Eva Bongaerts, et al. ‘Ambient black carbon reaches the kidneys’. In: Environment International 177 (2023), p. 107997.

[20] L. Rasking, K. Vanbrabant, P. Sun, et al. ‘Kidney morphological changes associated with early-life carbonaceous ultrafine particle exposure: A pathomics approach’. In: Environ Res 285.Pt 3 (2025), p. 122458.

[21] P. Bhargava and R. G. Schnellmann. ‘Mitochondrial energetics in the kidney’. In: Nat Rev Nephrol 13.10 (2017), pp. 629–646.

[22] L. S. Gewin. ‘Sugar or Fat? Renal Tubular Metabolism Reviewed in Health and Disease’. In: Nutrients 13.5 (2021).

[23] T. R. Sanches, A. C. Parra, P. Sun, et al. ‘Air pollution aggravates renal ischaemia-reperfusion-induced acute kidney injury’. In: J Pathol 263.4-5 (2024), pp. 496–507.

[24] T. Hou, Y. Jiang, J. Zhang, et al. ‘Kidney Injury Evoked by Fine Particulate Matter: Risk Factor, Causation, Mechanism and Intervention Study’. In: Adv Sci (Weinh) 11.43 (2024), e2403222.

[25] Y. S. Chen, H. Y. Lin, C. T. Lin et al. ‘Chronic, Environmentally Relevant PM(2.5) Exposure Exacerbates Metabolic Dysfunction-Associated Steatotic Liver Disease and Early-Stage Renal Dysfunction in a Rodent Model’. In: Kaohsiung J Med Sci (2026), e70206.

[26] W. Wang, J. Zhou, M. Chen, et al. ‘Exposure to concentrated ambient PM(2.5) alters the composition of gut microbiota in a murine model’. In: Part Fibre Toxicol 15.1 (2018), p. 17.

[27] Y. Xu, W. Wang, J. Zhou, et al. ‘Metabolomics analysis of a mouse model for chronic exposure to ambient PM(2.5)’. In: Environ Pollut 247 (2019), pp. 953–963.

[28] N. Percie du Sert, V. Hurst, A. Ahluwalia, et al. ‘The ARRIVE guidelines 2.0: Updated guidelines for reporting animal research’. In: PLoS Biol 18.7 (2020), e3000410.

[29] D. L. Holscher, N. Bouteldja, M. Joodaki, et al. ‘Next-Generation Morphometry for pathomics-data mining in histopathology’. In: Nat Commun 14.1 (2023), p. 470.

[30] John D. Storey and Robert Tibshirani. ‘Statistical significance for genomewide studies’. In: Proceedings of the National Academy of Sciences 100.16 (2003), pp. 9440–9445.

[31] Yoav Benjamini and Yosef Hochberg. ‘Controlling the False Discovery Rate: A Practical and Powerful Approach to Multiple Testing’. In: Journal of the Royal Statistical Society. Series B (Methodological) 57.1 (1995), pp. 289–300.

[32] C. C. L. van Aanhold, A. Koudijs, K. L. Dijkstra, et al. ‘The VEGF Inhibitor Soluble Fms-like Tyrosine Kinase 1 Does Not Promote AKI-to-CKD Transition’. In: Int J Mol Sci 23.17 (2022).

[33] M. I. Love, W. Huber and S. Anders. ‘Moderated estimation of fold change and dispersion for RNA-seq data with DESeq2’. In: Genome Biol 15.12 (2014), p. 550.

[34] T. Wu, E. Hu, S. Xu, et al. ‘clusterProfiler 4.0: A universal enrichment tool for interpreting omics data’. In: Innovation (Camb) 2.3 (2021), p. 100141.

[35] W. Luo and C. Brouwer. ‘Pathview: an R/Bioconductor package for pathway-based data integration and visualization’. In: Bioinformatics 29.14 (2013), pp. 1830–1.

[36] Pau Badia-i-Mompel, Jesús Vélez Santiago, Jana Braunger, et al. ‘decoupleR: ensemble of computational methods to infer biological activities from omics data’. In: Bioinformatics Advances 2.1 (2022).

[37] Sophia Müller-Dott, Eirini Tsirvouli, Miguel Vazquez, et al. ‘Expanding the coverage of regulons from high-confidence prior knowledge for accurate estimation of transcription factor activities’. In: Nucleic Acids Research 51.20 (2023), pp. 10934–10949.

[38] H. Wickham. ggplot2: Elegant Graphics for Data Analysis. Springer International Publishing, 2016.

[39] Katharina Herzog, Mia L. Pras-Raves, Martin A. T. Vervaart et al. ‘Lipidomic analysis of fibroblasts from Zellweger spectrum disorder patients identifies disease-specific phospholipid ratios[S]’. In: Journal of Lipid Research 57.8 (2016), pp. 1447–1454.

[40] M. Molenaars, B. V. Schomakers, H. L. Elfrink, et al. ‘Metabolomics and lipidomics in Caenorhabditis elegans using a single-sample preparation’. In: Dis Model Mech 14.4 (2021).

[41] B. V. Schomakers, J. Hermans, Y. R. J. Jaspers, et al. ‘Polar metabolomics in human muscle biopsies using a liquid-liquid extraction and full-scan LC-MS’. In: STAR Protoc 3.2 (2022), p. 101302.

[42] F. Rohart, B. Gautier, A. Singh and K. A. Le Cao. ‘mixOmics: An R package for ‘omics feature selection and multiple data integration’. In: PLoS Comput Biol 13.11 (2017), e1005752.

[43] G. A. Noordmans, Y. Huang, H. Savage, et al. ‘Genetic analysis of intracapillary glomerular lipoprotein deposits in aging mice’. In: PLoS One 9.10 (2014), e111308.

[44] Florian Rohart, Benoît Gautier, Amrit Singh and Kim-Anh Lê Cao. ‘mixOmics: An R package for ‘omics feature selection and multiple data integration’. In: PLoS computational biology 13.11 (2017), e1005752.

[45] H. Tsugawa, T. Ishihara, K. Ogasa, et al. ‘A lipidome landscape of aging in mice’. In: Nat Aging 4.5 (2024), pp. 709–726.

[46] Alla Mitrofanova, Sandra Merscher and Alessia Fornoni. ‘Kidney lipid dysmetabolism and lipid droplet accumulation in chronic kidney disease’. In: Nature Reviews Nephrology 19.10 (2023), pp. 629–645.

[47] A. Baker, T. Lanyon-Hogg and S. L. Warriner. ‘Peroxisome protein import: a complex journey’. In: Biochem Soc Trans 44.3 (2016), pp. 783–9.

[48] L. M. Sanderson, T. Degenhardt, A. Koppen, et al. ‘Peroxisome proliferator-activated receptor beta/delta (PPARbeta/delta) but not PPARalpha serves as a plasma free fatty acid sensor in liver’. In: Mol Cell Biol 29.23 (2009), pp. 6257–67.

[49] S. Li, K. K. Nagothu, V. Desai, et al. ‘Transgenic expression of proximal tubule peroxisome proliferator-activated receptor-alpha in mice confers protection during acute kidney injury’. In: Kidney Int 76.10 (2009), pp. 1049–62.

[50] P. Ranea-Robles, H. Chen, B. Stauffer, et al. ‘The peroxisomal transporter ABCD3 plays a major role in hepatic dicarboxylic fatty acid metabolism and lipid homeostasis’. In: J Inherit Metab Dis 44.6 (2021), pp. 1419–1433.

[51] Y. A. Hong and R. Inagi. ‘Endoplasmic reticulum-mediated organelle crosstalk in kidney disease’. In: Nat Rev Nephrol 21.11 (2025), pp. 736–755.

[52] Roel Vermeulen, Emma L. Schymanski, Albert-László Barabási and Gary W. Miller. ‘The exposome and health: Where chemistry meets biology’. In: Science 367.6476 (2020), pp. 392–396.

[53] S. J. Pai, T. S. Carter, C. L. Heald and J. H. Kroll. ‘Updated World Health Organization Air Quality Guidelines Highlight the Importance of Non-anthropogenic PM(2.5)’. In: Environ Sci Technol Lett 9.6 (2022), pp. 501–506.

[54] IQAir. 2023 World Air Quality Report. Report. IQAir, 2024.

[55] T. C. Chan, Z. Zhang, B. C. Lin, et al. ‘Long-Term Exposure to Ambient Fine Particulate Matter and Chronic Kidney Disease: A Cohort Study’. In: Environ Health Perspect 126.10 (2018), p. 107002.

[56] Y. Feng, M. R. Jones, N. M. Chu, D. L. Segev and M. McAdams-DeMarco. ‘Ambient Air Pollution and Mortality among Older Patients Initiating Maintenance Dialysis’. In: Am J Nephrol 52.3 (2021), pp. 217–227.

[57] I. Da Silva, M. E. G. Calderon, A. D. Peralta, et al. ‘Chronic PM(2.5) exposure and increased risk of hospitalization for kidney disease in Sao Paulo, Brazil’. In: Sci Rep 16.1 (2026).

[58] S. K. Nigam, W. Wu, K. T. Bush, et al. ‘Handling of Drugs, Metabolites, and Uremic Toxins by Kidney Proximal Tubule Drug Transporters’. In: Clin J Am Soc Nephrol 10.11 (2015), pp. 2039–49.

[59] M. Lu, Z. Zhan, D. Li, et al. ‘Protective role of vitamin D receptor against mitochondrial calcium overload from PM(2.5)-Induced injury in renal tubular cells’. In: Redox Biol 80 (2025), p. 103518.

[60] W. Chen, M. Liu, J. Quan, et al. ‘PM(2.5) induces mitochondrial damage-triggered ferroptosis in renal tubular cells leading to renal injury’. In: Chem Biol Interact 435 (2026), p. 112163.

[61] Y. Zhang, Q. Li, M. Fang et al. ‘The Kidney Injury Induced by Short-Term PM(2.5) Exposure and the Prophylactic Treatment of Essential Oils in BALB/c Mice’. In: Oxid Med Cell Longev 2018 (2018), p. 9098627.

[62] H. Wang, L. Ma, Y. Guo, et al. ‘PM(2.5) Exposure Induces Glomerular Hyperfiltration in Mice in a Gender-Dependent Manner’. In: Toxics 12.12 (2024).

[63] H. M. Kang, S. H. Ahn, P. Choi, et al. ‘Defective fatty acid oxidation in renal tubular epithelial cells has a key role in kidney fibrosis development’. In: Nat Med 21.1 (2015), pp. 37–46.

[64] V. Miguel, J. Tituaña, J. Ignacio Herrero et al. ‘Renal tubule Cpt1a overexpression protects from kidney fibrosis by restoring mitochondrial homeostasis’. In: Journal of Clinical Investigation 131.5 (2021).

[65] Z. Ni, C. Cao, Y. Tian, et al. ‘Trans-Omics Integration Reveals That the Kidney Contributes to Systemic Aging via Sexually Dimorphic Accumulation of Glycosphingolipids’. In: MedComm (2020) 7.3 (2026), e70669.

[66] M. Honsho, S. Asaoku and Y. Fujiki. ‘Posttranslational regulation of fatty acyl-CoA reductase 1, Far1, controls ether glycerophospholipid synthesis’. In: J Biol Chem 285.12 (2010), pp. 8537–42.

[67] Z. Hu, Y. Wang, C. Liu, et al. ‘From biosynthesis to function: the roles of ether lipids in cancer development and treatment’. In: Lipids Health Dis 24.1 (2025), p. 377.

[68] A. Karagiota, G. Chachami and E. Paraskeva. ‘Lipid Metabolism in Cancer: The Role of Acylglycerolphosphate Acyltransferases (AGPATs)’. In: Cancers (Basel) 14.1 (2022).

[69] K. Huber, S. Garg, L. Schlautmann, et al. ‘Phosphatidic acid phosphatase LPIN1 in phospholipid metabolism and stemness in hematopoiesis and AML’. In: Hemasphere 9.4 (2025), e70118.

[70] Y. Horibata, O. Elpeleg, A. Eran, et al. ‘EPT1 (selenoprotein I) is critical for the neural development and maintenance of plasmalogen in humans’. In: J Lipid Res 59.6 (2018), pp. 1015–1026.

[71] Weida Wu, Alice R. Lam, Kayla Suarez et al. ‘Plasma membrane folding enables constant surface area-to-volume ratio in growing mammalian cells’. In: bioRxiv (2025), p. 2024.07.02.601447.

[72] H. Kikuchi, C. L. Chou, C. R. Yang, et al. ‘Signaling mechanisms in renal compensatory hypertrophy revealed by multi-omics’. In: Nat Commun 14.1 (2023), p. 3481.

[73] M. Zhang, H. Ni, Y. Lin, et al. ‘Renal aging and its consequences: navigating the challenges of an aging population’. In: Front Pharmacol 16 (2025), p. 1615681.

[74] J. E. Martin and M. T. Sheaff. ‘Renal ageing’. In: J Pathol 211.2 (2007), pp. 198–205.

[75] A. Denic, J. C. Lieske, H. A. Chakkera, et al. ‘The Substantial Loss of Nephrons in Healthy Human Kidneys with Aging’. In: J Am Soc Nephrol 28.1 (2017), pp. 313–320.

[76] X. Qu, Y. Shi, L. Li and T. Liu. ‘Compensatory nephron hypertrophy: mechanisms, pathophysiology dynamics, and clinical implications in acute kidney injury and chronic kidney disease’. In: Kidney Res Clin Pract (2026).

[77] A. Sharma, M. J. Mucino and C. Ronco. ‘Renal functional reserve and renal recovery after acute kidney injury’. In: Nephron Clin Pract 127.1-4 (2014), pp. 94–100.

