## Supplementary Table S1 for "Integrated multi-omics reveals kidney metabolic remodeling following chronic exposure to real-world PM2.5 during aging"

**Supplementary Table S1. Kidney function parameters measured in metabolic cages.**

| **Timepoint** | **Parameter** | **Units** | **FA(n)** | **PM 2.5 (n)** | ***P* value** |
| --- | --- | --- | --- | --- | --- |
| 9 months | Body weight # | g | 32.729 ± 0.917 (7) | 30.263 ± 0.579 (8) | 0.0205 * |
|  | Urinary Volume # | mL/Day | 0.811 ± 0.126 (7) | 1.200 ± 0.241 (8) | 0.2319 |
|  | Urinary Osmolality | mOsm/L | 956.4 ± 93.085 (7) | 1038.5 ± 67.364 (8) | 0.4799 |
|  | Sodium Excretion | mEq/Day | 0.062 ± 0.010 (7) | 0.089 ± 0.013 (8) | 0.1355 |
|  | Potassium excretion # | mEq/Day | 0.094 ± 0.011 (7) | 0.148 ± 0.018 (8) | 0.0304 * |
| 18 months | Body weight # | g | 28.300 ± 1.479 (5) | 29.363 ± 0.635 (8) | 0.9145 |
|  | Urinary Volume | mL/Day | 1.607 ± 0.273 (5) | 1.333 ± 0.194 (8) | 0.4201 |
|  | Urinary Osmolality | mOsm/L | 1066.6 ± 115.2 (5) | 912.9 ± 66.3 (7) | 0.2443 |
|  | Sodium Excretion | mEq/Day | 0.104 ± 0.026 (5) | 0.104 ± 0.021 (7) | 0.9837 |
|  | Potassium excretion | mEq/Day | 0.126 ± 0.019 (5) | 0.124 ± 0.015 (7) | 0.9453 |

*Data are presented as mean ± SEM (n).*

*Sample size (n) per group is indicated in column headers; Due to mortality during the 18-month study period, the number of animals varied across sampling time points;*

*Statistical comparisons between groups were performed using an unpaired t-test or the Mann–Whitney U test (#), as appropriate.*

** p value < 0.05 was considered statistically significant.*
